# Material-Intrinsic Osteo-Immunomodulation by Redirecting Innate Immune Recognition of a Sulfated Polysaccharide

**DOI:** 10.64898/2026.12.23.776452

**Authors:** Tanmay Gupta, Pritish Rath, Viktoriya Pakharenko, Abhijit Vyas, Samit Kumar Nandi, Subrata Bandhu Ghosh, Sanchita Bandyopadhyay-Ghosh, Mohini Sain

## Abstract

Carrageenan, a sulfated polysaccharide similar in structure to glycosaminoglycans, is a promising material for bone tissue engineering (BTE). However, its tendency to trigger inflammation through TLR4 activation limits its therapeutic translation. This work reports the covalent derivatization of the pendant hydroxyl moieties of kappa carrageenan (κC) to synthesize two distinct derivatives: carboxymethyl-κC (C-κC) and methacryloyl-κC (M-κC). These chemical substitutions were designed to induce a conformational reorganization of the polysaccharide backbone to reduce TLR4 recognition and foster a regenerative immune response. Both C-κC and M-κC, acting independent of exogenous immunomodulatory factors, attenuated TLR4-associated inflammatory responses and promoted anti-inflammatory, pro-repair macrophage phenotypes (CD206^+^/Ly6C^low^), while enhancing osteogenic signaling. Notably, C-κC achieved a favorable balance between immunomodulation and bone regeneration. TLR4 inhibition studies further supported the mechanistic role of TLR4-associated inflammatory signaling modulation in promoting an alternative macrophage phenotype. In-vivo, C-κC triggered a transient immune response resembling native tissue regeneration that facilitated robust osseointegration and active tissue remodeling. In contrast, M-κC promoted fibrous encapsulation and achieved only partial, non-uniform integration. These findings demonstrate that targeted immunomodulation, rather than broad immunosuppression, supports functional regeneration. These functionalized κC derivatives offer a scalable, material-intrinsic, and exogenous-factor-independent immunoinstructive platform for bioprinting of BTE scaffolds.

## 1. Introduction

Sulfated glycans (SGs), such as osteomodulin and biglycan, are essential components of the extracellular matrix (ECM), significantly influencing its functional properties. These SGs interact with a wide range of ligands, including growth factors, cytokines, and extracellular matrix components, thereby modulating processes such as cell proliferation, migration, and differentiation [1]. In bone tissue engineering (BTE), SGs contribute to collagen fibrillogenesis and osteogenic differentiation; regulate bone mass and toughness and enhance matrix mineralization [2,3].

Carrageenan, a class of marine sulfated glycan, is an effective analogue for endogenous SGs due to its structural similarity and favorable biological properties. Carrageenans, especially κ-carrageenan (κC), have been associated with increased mineralisation, GAG and collagen synthesis, upregulation of osteogenic markers, and enhanced osteogenic differentiation, along with antimicrobial and antitumor properties [4–7].

However, carrageenans have long been used as pro-inflammatory agents in experimental models. As early as 1962, carrageenan-induced paw edema in rats was established as a standard assay for anti-inflammatory drug screening [8]. Subsequent studies showed that carrageenan promotes macrophage-driven inflammation and upregulates pro-inflammatory cytokines such as TNF-α, IL-1β, IL-6, and CINC-1, followed by gradual resolution [9,10]. These effects are exacerbated by with low molecular weight or non-gelling forms of carrageenan, such as ι-carrageenan, which carry a higher degree of sulfation. While the in-vivo inflammatory response of such carrageenans is relatively well understood, the immunological response of κC based scaffolds (both in-vitro and in-vivo), especially in the purview of BTE, is poorly addressed in the literature [6,11–13].

More recent studies have attributed the pro-inflammatory potential of κC to its capacity to activate pattern recognition receptors (PRRs) [14,15]. Particularly, toll-like receptor 4 (TLR4) has been identified as a key upstream receptor required for κC-induced cytokine (such as TNF-α and IL-1β) production and pro-inflammatory stimulation of macrophages [10]. Subsequent reviews have highlighted that the recognition of polysaccharides by TLR4 is not uniform but influenced by distinct structural features such as molecular weight, chain conformations, glycosidic linkage types, and sulfate contents [15,16]. This inflammatory response is not exclusive to marine-derived polysaccharides. Endogenous GAGs, such as chondroitin sulphate (CS), have also been implicated in TLR4-mediated inflammation in the context of spinal cord injury [17].

Popa et al. investigated the biocompatibility of ion-crosslinked κC gels in rats, reporting elevated local inflammation and increased macrophage and polymorphonuclear (PMN) infiltration compared to agarose controls [18]. While cytokine analysis showed transient expression of IL-1α and IFN-γ that resolved after two weeks, the study lacked quantitative rigor, used an inadequate positive control, and reported complete κC gel degradation by Day 7 in a 21-day study. Similar limitations are common across biocompatibility studies of κC-based hydrogels [19].

In recognition of the immunogenic properties of biomaterials, a paradigm shift in BTE has been towards designing materials with osteo-immunomodulatory properties that actively shape the host immune environment to favor regeneration [20–22]. Nevertheless, many such approaches rely on exogenous growth factors, whose delivery and retention can be difficult to control and may require complex, poorly scalable engineering strategies [23].

A recent study involving bone ECM inspired bioink comprising κC was reported by our group [24]. Although, enhanced in-vitro osteogenicity was observed through upregulation of extracellular signal-regulated kinase (ERK) and focal adhesion, signs of inflammatory activation and delayed new bone formation were observed during animal studies. The authors hypothesize that chemical substitution of pendant hydroxyl groups of κC with bulkier groups provides an efficient and scalable strategy for altering its molecular structure, thereby modulating PRR engagement. This structural alteration is proposed to influence macrophage polarization, promoting pro-repair or anti-inflammatory phenotypes that support enhanced osteogenic activity.

## 2. Main

In the current study (graphically represented in Scheme 1), the authors employed carboxymethyl and methacryloyl groups to introduce pendant substitution on the κC backbone. The resulting carboxymethyl κC (C-κC) and methacryloyl κC (M-κC) polymers were further used to formulate bone extracellular matrix (bECM) inspired bioinks. These were investigated for their immunogenic and osteogenic responses in-vitro, as well as in-vivo (using rabbit models). Furthermore, foreign body reaction (FBR) of the κC-based gels was assessed through subcutaneous implantation. Emphasis was placed on minimizing the effects of confounding factors, such as molecular weight, gel stiffness, and degradation rates, across the bioink samples.

**Scheme 1:**
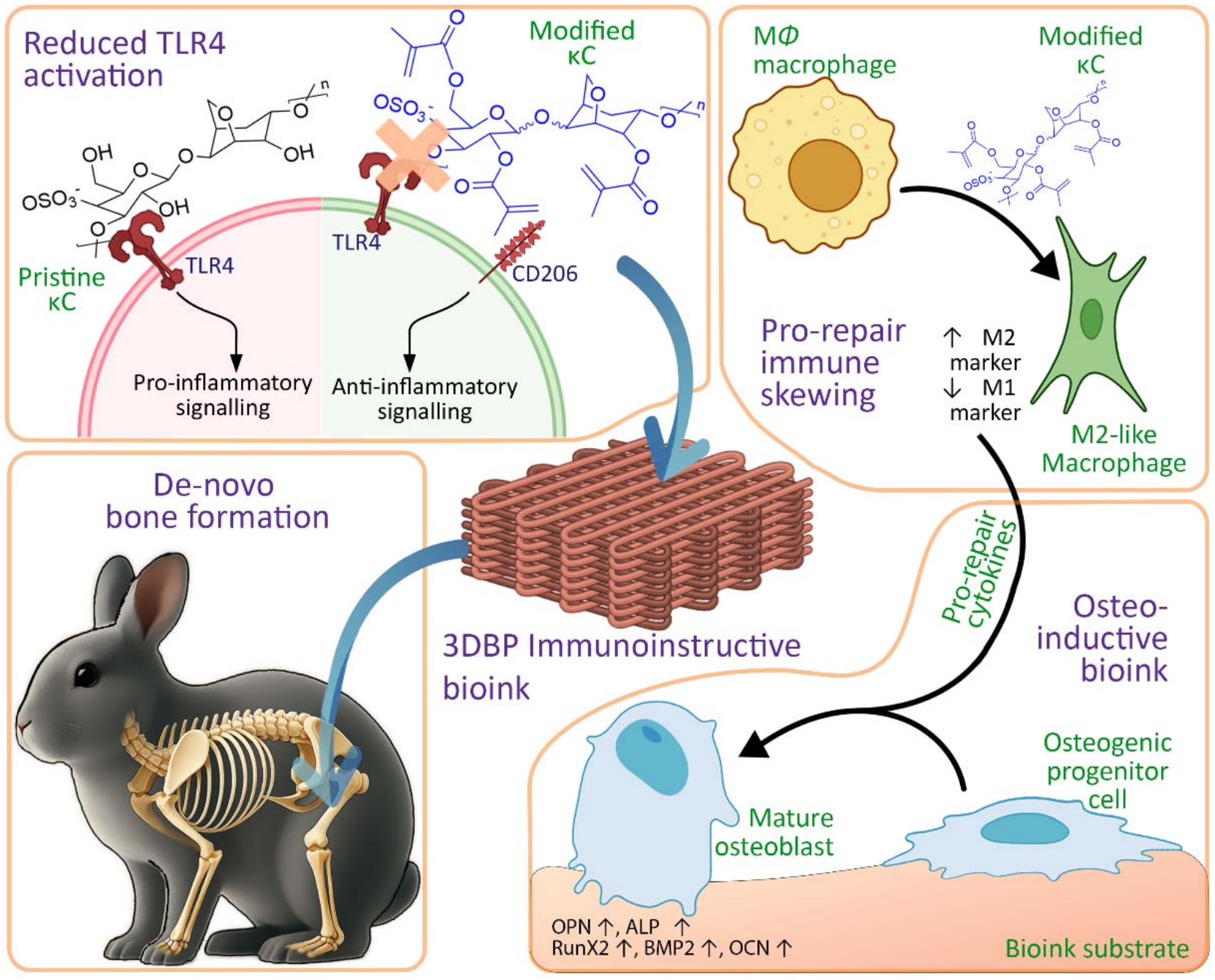
Graphical representation of the multi-layered interactions influenced by the chemical functionalization of kappa carrageenan (κC). Reduced TLR4 activation observed in chemically derivatized κC, accompanied by increased CD206 activation (top left). Altered pattern recognition receptor (PRR) engagement resulting in anti-inflammatory, pro-repair skewing marked by increased CD206^+^/Ly6C^low^ phenotype and reduced iNOS expression (top right). Functionalized κC incorporated in bone extracellular matrix (ECM)-inspired bioink exhibits excellent printability and controlled immune activation (center). Pro-repair cytokines in conjunction with derivatized κC-based bioink results in enhanced osteo-differentiation (bottom right). In-vivo evaluation of the immunoinstructive bioink further exhibits superior de-novo bone formation.

### 2.1. Physiochemical properties of κC based biopolymers

The hydroxyl group substitution on the κC chains was initially verified by FTIR-ATR analysis of freeze-dried carrageenans (κC, M-κC, and C-κC) (Figure S1, Table S1). Peaks at ∼930 cm⁻¹ (3,6-anhydrogalactose) and ∼845 cm⁻¹ (galactose-4-sulfate) were retained across all samples, with minor broadening but no significant shifts, indicating preservation of the core κC structure. In the 1600–1800 cm⁻¹ region, C-κC and M-κC displayed new peaks and broadening consistent with the introduction of -C=O functionalities from carboxyl and ester groups, respectively [25–27]. The 1220–1260 cm⁻¹ peaks in the sulfate ester region exhibited broadening and intensification in both derivatives, indicating changes in the local environment of sulfate groups. The 1020–1080 cm⁻¹ region, associated with glycosidic and ring C–O stretching, also showed broadening and increased absorbance, suggesting structural perturbation in the polysaccharide backbone. Representative images of κC, C-κC, and M-κC molecules have been provided in Figure 1a.

**Figure 1:**
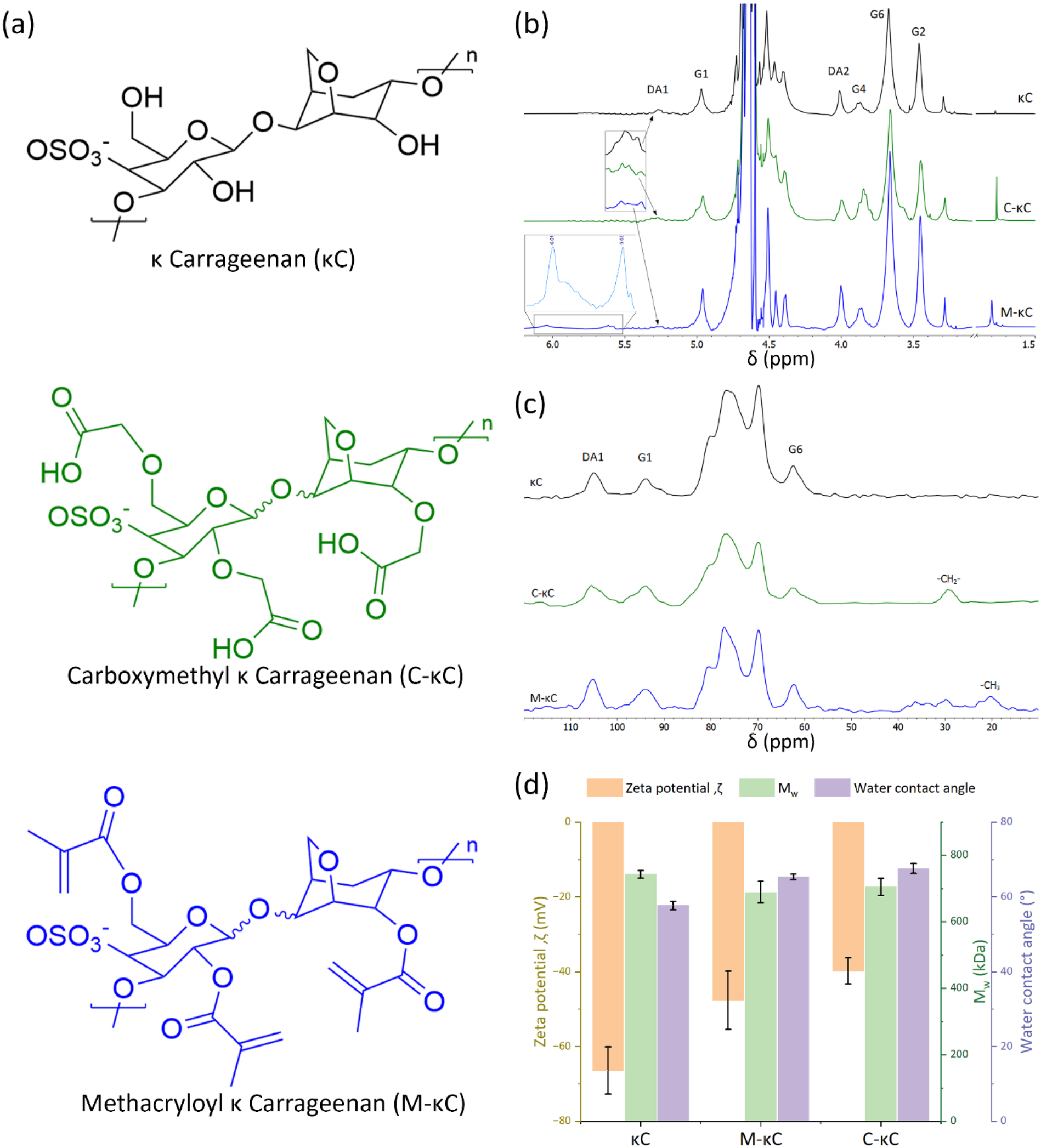
Chemical characterization of functionally modified κ carrageenan (κC). (a) Chemical structure of κC, carboxymethyl κC (C-κC), and methacryloyl κC (M-κC). (b) ^1^ H NMR, and (c) ^13^ C NMR of spectra of κC, C-κC, and M-κC, exhibiting successful functionalization of base polymer and alterations in its stereochemical structure. (d) Zeta potential, molecular weight (M_w_), and water contact angle (WCA) of κC, C-κC, and M-κC showing progressive increase in zeta potential and WCA, along with preservation of M_w_.

The success of the substitution reaction was further evaluated using ¹H and ¹³C NMR studies on κC-based polymers. In the ¹H NMR spectra of κC (Figure 1b), peaks at δ4.1 and 3.7 ppm correspond to protons on the polymer chain at C2 of the DA unit (DA2), and C6 of the G unit (G6), respectively [26]. The emergence of an overlapping peak at δ3.6 and increased signal intensity in the ¹H NMR spectra of C-κC suggests the presence of protons from the -CH₂- group introduced by the carboxymethyl substitution.

Furthermore, in the ¹³C NMR spectra, peaks at δ62.4, δ94.0, and δ105.0 in κC were assigned to G6, DA1, and G1 carbons respectively (Figure 1c). The emergent broad resonances at δ70.8 and 58.9 ppm in C-κC are attributed to overlapping signals from substitution at DA2 and G6, respectively [26,28]. The ¹H NMR spectra of M-κC (Figure 1b) displayed doublets between δ5.5–6.1 ppm and an additional peak between δ1.8–2.0 ppm, attributed to vinyl protons and methyl group protons, respectively [27]. Additionally, the emergence of a new peak at δ20.0 in M-κC is attributed to -CH_3_ [26,28]. Together, the ¹H and ¹³C NMR spectra of C-κC and M-κC confirm the successful substitution of carboxymethyl and methacryloyl groups (respectively) on the κC backbone. The degree of substitution (DoS) for C-κC was determined to be 41.1 ± 2.7%, while that of M-κC was calculated to be 36.3 ± 4.8%.

Moreover, signals corresponding to the anomeric protons of DA1 and G1 were observed around δ4.97 and δ5.3 ppm in κC, respectively. In C-κC, a broadening of the anomeric region was observed, suggesting increased microheterogeneity or substitution-induced conformational changes; whereas in M-κC, the peak intensity of this region was significantly reduced and poorly resolved. The peak area (normalised to that of ring protons δ3.4–4.2 ppm) progressively increased for DA1 and reduced for G1 in functionalized κC (Table S2). This shift in anomeric signals’ proportions may reflect preferential substitution at the galactose unit, in addition to structural reorganization of the polymer chain upon functionalization.

After confirming the successful derivatization of C-κC and M-κC, the effect of chemical substitution on physical properties was evaluated. Functionalization of κC with either carboxymethyl or methacryloyl groups resulted in an increase of zeta potential to -40.3 ± 0.9 and -48 ± 1.8 mV, respectively, compared to -66 ± 0.6 mV for κC (as shown in Figure 1d). Furthermore, both C-κC and M-κC exhibit a marginal reduction in molecular weight (M_w_, ∼5% and ∼7%, respectively) when compared to pristine κC (as shown in Figure 1d), despite the anticipated increase in M_w_ due to the additional functional groups. The reduction in M_w_ may be attributed to partial thermal degradation of the κC chains. Additionally, an increase in surface hydrophobicity was observed via static water contact angle measurements (Figure 1d), with values increasing from 57.7 ± 1.13° for κC to 65.4 ± 0.72° and 67.5 ± 1.30° for C-κC and M-κC, respectively.

Uncrosslinked bioinks were assessed for shear recovery (a measure of recovery of initial strength after extrusion, indicating printability), as shown in Table S3. Owing to stronger hydrogen bonding and electrostatic interactions, κC bioink exhibits the highest recovery of 75.1 ± 3.4%, followed by M-κC bioink and C-κC bioink (with 71.6 ± 4.6% and 68.4 ± 3.9% recovery, respectively). The 3D-printed lattices from κC-based bioinks are shown in Figure 2a i-iii. Although, C-κC and M-κC-based inks display slightly greater lateral spreading, the overall print quality remains acceptable.

**Figure 2:**
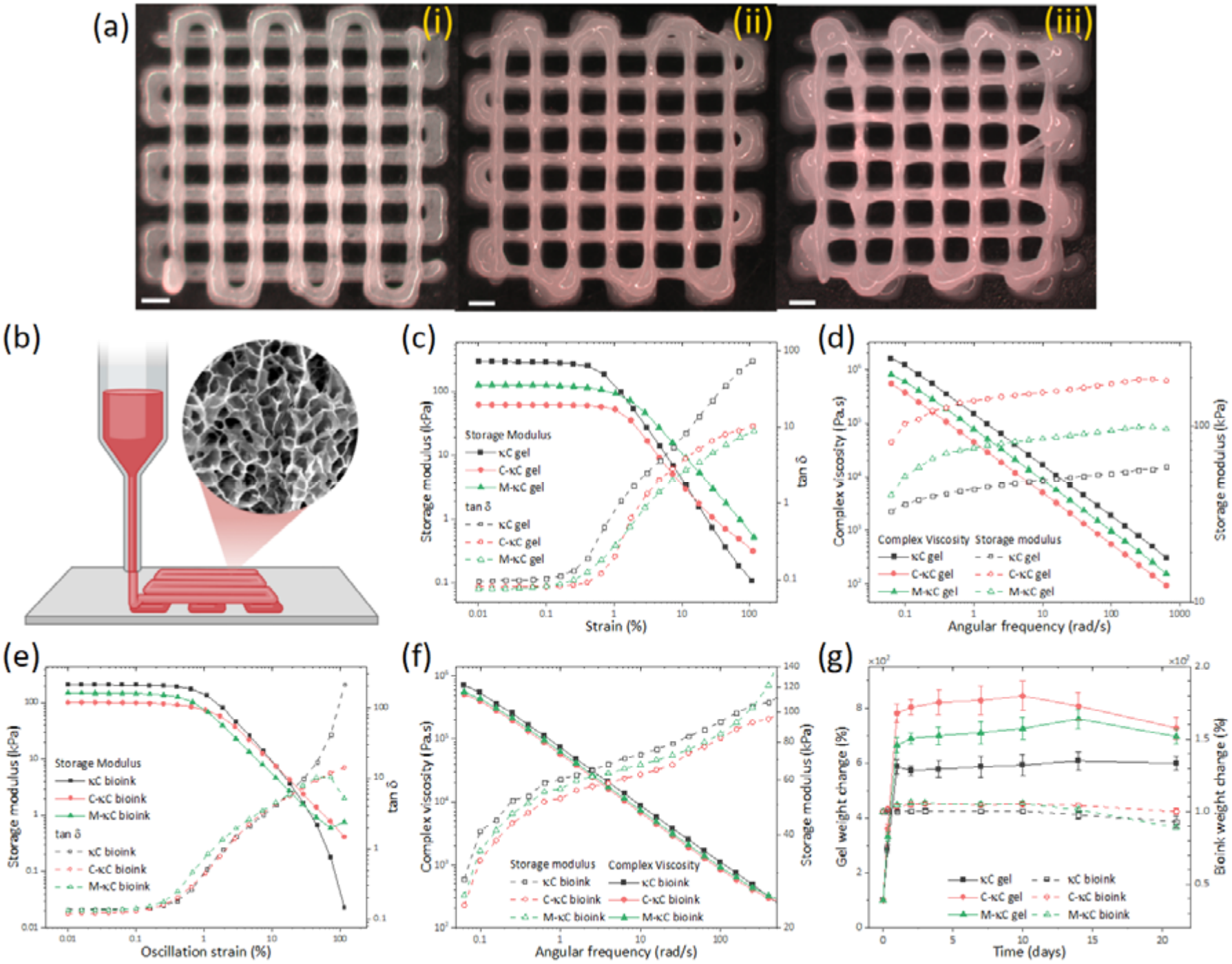
Printability characterization of functionally modified κC-based bioinks and gels. (a) Representative images of 3D printed (i) κC, (ii) C-κC, and (iii) M-κC bioinks showing excellent printability for all compositions. (b) Graphical representation of the 3D printable bioink, along with the FE-SEM of ‘TRICE’ bioink (inset) showing macroporous intra-structure. Rheological examination of κC-based gels (c) strain sweeps, and (d) frequency sweeps. Rheological examination of κC-based bioinks (e) strain sweeps, and (f) frequency sweeps. (g) Degradation of κC-based gels and κC-based bioinks in physiological conditions. Collectively showing minimal variation in physical properties bioinks despite the chemical derivatization.

The mechanical properties of the κC-based hydrogels were characterized via rheometric analysis. Crosslinked gels prepared from 5% (w/v) κC, M-κC, and C-κC were analyzed to assess the impact of chemical derivatization on viscoelastic behavior. Amplitude sweep tests conducted at room temperature (Figure 2c) identified a well-defined linear viscoelastic (LVE) region, with M-κC gels maintaining linearity up to approximately 1% strain. Beyond this, all gels exhibited a crossover point (where the loss modulus, G", surpassed the storage modulus, G’) between 2–10% strain (Figure 2c), indicating the onset of structural breakdown. Functionalization significantly affected gel integrity, with C-κC and M-κC gels displaying approximately 75% and 50% reductions in gel strength, respectively, compared to κC gels.

Since only a small variation in M_w_ of functionalized polymers was observed (Figure 1d), this reduction in gel strength is primarily attributed to the reduced hydrogen bonding and ionic crosslinking. Frequency sweeps of the gels (Figure 2d) indicate their stability within the tested frequency range, in addition to shear-thinning behavior.

Viscoelastic assessment of the κC-based bioinks was also performed to evaluate their printability and structural fidelity. Consistent with trends observed in the gel formulations, the yield stress (τ_y_) of the bioink was sensitive to the chemical functionalization of κC backbone (Figure 2e). However, their influence was moderated in the multicomponent bioink. κC bioink, M-κC bioink, and C-κC bioink exhibited τ_y_ of 112.5 ± 5.6 kPa, 104.2 ± 7.9 kPa, and 99.3 ± 8.1 kPa, respectively. Dynamic oscillatory frequency sweeps performed on the bioinks further confirmed their stability within the test range, as shown in Figure 2f.

Next, the hydrolytic degradation of κC gels and bioinks formulated with functionalized κC was observed under physiological conditions (Figure 2g). The swelling characteristics of κC-based gels in simulated body fluid (SBF) at 37°C showed three phases: an initial rapid water uptake phase lasting one to two days, followed by a plateau with minimal weight gain over approximately two weeks, and finally a degradation phase typically beginning at the end of two weeks of incubation. After two weeks, the gels became fragile to handle, indicating a reduced degree of crosslinking. The functionalized κC gels (M-κC and C-κC) displayed higher water uptake and a distinct weight reduction after two weeks of incubation, likely due to decreased gel strength from inferior ionic crosslinking and reduced hydrogen bonding introduced by the functional groups.

To model physiological degradation, κC-based bioinks (κC bioink, M-κC bioink, and C-κC bioink) were evaluated in SBF containing collagenase enzyme at 37 °C. Unlike the swelling seen in κC gels, the initial solvent uptake was balanced by gelatin degradation in the hydrogels by collagenase. None of the bioinks showed notable signs of degradation within two weeks, however, significant degradation, particularly in functionalized κC bioinks, was observed at Day 21. Notably, the degree of variation in degradation behavior due to κC functionalization was considerably reduced in the bioinks.

### 2.2. In-vitro evaluation of immunomodulatory and osteogenic potential

Two-part study on the in-vitro response of the κC based biomaterials involved assaying the immunogenic response of murine macrophages to κC, C-κC, and M-κC, followed by indirect co-culture (using conditioned media) of murine pre-osteoblast cells with κC, C-κC, and M-κC bioinks.

### Divergent immune response to κC treatments

Initial screening of the feasible polymer concentration was performed by examining the dose dependent response of RAW264.7 cells to κC (0-500 μg/ml) (Figure S2a-c). After 24 hrs, concentrations up to 250 μg/ml showed a significant increase in metabolic viability, accompanied by increased nitrite and reactive oxygen species (ROS) expression, both normalised to relative cell viability. However, at concentrations above 250 μg/ml cellular activity decreased, while nitrite and ROS levels continued to increase, indicating elevated cellular stress. As such, concentrations below 250 μg/ml were considered non-toxic, and 200 μg/ml was used for subsequent experiments. Interleukin 4 (IL-4) and lipopolysaccharide (LPS) were used as positive controls for anti-inflammatory and inflammatory polarisation, respectively.

While κC and C-κC exposure resulted in metabolic viability comparable to the NT control on both Day 1 and Day 2, treatment with M-κC consistently yielded higher viability (1.36 ± 0.120 on Day 2; Figure 3a i).

**Figure 3:**
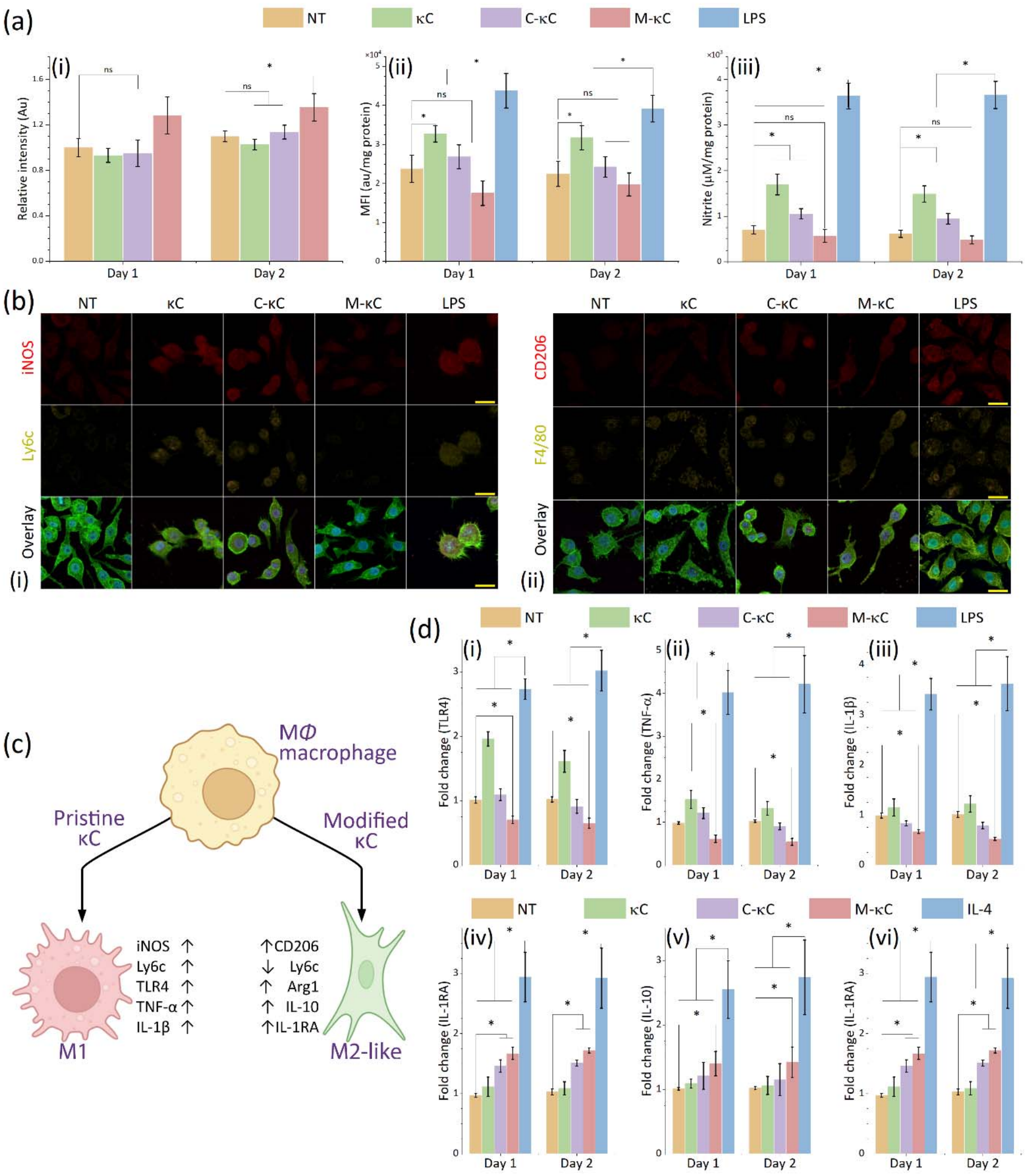
In-vitro immunological behaviour of functionally modified kappa carrageenan-based biomaterials. (a) (i) Relative metabolic viability showing biocompatibility of untreated control (NT), κC, C-κC, and M-κC groups; (ii) intracellular reactive oxygen species (ROS) expression, and (iii) nitrite expression profiles normalised with protein expression. (b) Representative immunofluorescence images (i) Ly6c (yellow), iNOS (red), actin (green) and Hoechst 33342 (blue); and (ii) F4/80 (yellow), CD206 (red), actin (green), and Hoechst 33342 (blue) for NT, κC, C-κC, M-κC, and positive controls. Scale bar 20 μm. (c) Graphical representation of the modulation of macrophage polarization states by pristine κC and functionalized κC. (d) Fold change from RT-qPCR for (i-iii) inflammatory markers TLR4, TNF-α, and IL-1β; (iv-vi) for anti-inflammatory markers Arg1, IL-1, and IL-1RA. Consistently showing pro-inflammatory activation from LPS and κC, and anti-inflammatory polarisation (M2-like) along with pro-repair phenotype shift observed with derivatized κC.

Analysis of intracellular ROS production revealed distinct patterns influenced by the carrageenan variants (Figure 3a ii). LPS treatment served as a strong inducer of ROS, exhibiting the highest levels on both days. κC treatment also led to elevated ROS production, particularly on Day 1 (1.4 ± 0.22 times of NT), while C-κC showed levels closer to the untreated control (1.1 ± 0.20 times of NT). Conversely, M-κC treatment consistently resulted in the lowest ROS levels, falling below those of the NT control across the experimental period (0.7 ± 0.17 and 0.9 ± 0.18 times of NT at Day 1 and Day 2 respectively).

Nitrite production, indicative of nitric oxide synthesis, was markedly influenced by the treatments (Figure 3a iii). LPS induced a substantial increase in nitrite levels on both Day 1 and Day 2. Likewise, κC treatment also resulted in increased nitrite production (1.7 ± 0.22 mM/mg compared to 0.7 ± 0.09 mM/mg for the NT control at Day 1), although to a lesser extent than LPS. In contrast, M-κC treatment resulted in nitrite levels similar to or below the NT control at all time points, suggesting a different impact on this inflammatory mediator. C-κC showed a moderate increase in nitrite production (1.0 ± 0.11 mM/mg at Day 1).

Protein expression was assayed through immunofluorescence. Markers for inflammatory response (iNOS and Ly6c) were highly elevated for positive control (LPS) relative to NT control (as shown in Figure 3b i and Figure S2d). Consistent with nitrite expression trends, moderate elevation of both iNOS and Ly6C proteins were observed with κC (1.6 ± 0.07 and 1.5 ± 0.08 times versus NT, respectively) and C-κC (1.5 ± 0.08 and 1.4 ± 0.07 times versus NT, respectively). In contrast, M-κC exhibited downregulation of inflammatory proteins (0.6 ± 0.06 and 0.6 ± 0.03 times versus NT, respectively). Conversely, CD206 (a marker for M2 phenotype) was elevated for all samples except NT control, with the highest expression being for IL-4 positive control, followed by M-κC (5.58 ± 0.72 times versus NT, Figure 3b ii and Figure S2e). An insignificant difference in CD206 expression was observed between C-κC and κC. Furthermore, insignificant variation in F4/80 values were observed for all treated samples.

Evaluation of gene expression profiles by RT-qPCR, further revealed strong upregulation of pro-inflammatory markers such as IL-1β, TLR4, and TNF-α by LPS (Figure 3d i-iii). κC treatment also led to increased expression of these genes, particularly on Day 1 (2.0 ± 0.11, 1.5 ± 0.21, and 1.15 ± 0.17 times fold change in TLR4, TNF-α, and IL-1β, respectively) confirming its pro-inflammatory signaling capacity.

Conversely, M-κC treatment consistently resulted in decreased expression of TLR4, TNF-α, and IL-1β (0.70 ± 0.058, 0.61 ± 0.089 and 0.67 ± 0.040, respectively) suggesting a potential dampening effect on these inflammatory pathways. Although C-κC elicited a moderate upregulation of inflammatory genes on Day 1 (1.2 ± 0.13 times fold change in TNF-α); signs of resolutions were observed on Day 2, with TLR4 and TNF-α being insignificantly different from NT control and a mild reduction in IL-1β expression.

In contrast, markers associated with alternative macrophage activation, were significantly upregulated by M-κC and C-κC treatments (7.8 ± 2.61 and 5.9 ± 1.25 change in Arg1 on Day 2, Figure 3d iv-vi). A smaller but significant increase in IL-10 and IL-1Ra expression was further observed with M-κC (1.4 ± 0.24 and 1.5 ± 0.05 respectively). Insignificant change for anti-inflammatory genes was observed in case of κC treated samples. Figure 3c graphically represents the divergent macrophage response observed from κC and modified κC treatments.

### TLR4 inhibition attenuates the inflammatory response to κC

TLR4 inhibitor TAK-242 was further employed to gain mechanistic insights into the divergent response. Macrophages were treated with κC in the absence (κC−) or presence (κC+) of TAK-242, while untreated cells (NT) and macrophages treated with C-κC or M-κC without TAK-242 were included as comparative controls. An insignificant change in metabolic viability was observed in all groups after 24 hrs (Figure 4a). In contrast, intracellular ROS levels were significantly increased in the κC−, κC+, and C-κC groups relative to NT (Figure 4b). Notably, inhibition of TLR4 significantly reduced intracellular ROS in κC-treated cells (κC+) compared with κC−. Although the ROS levels remained higher than those observed with C-κC and M-κC.

**Figure 4:**
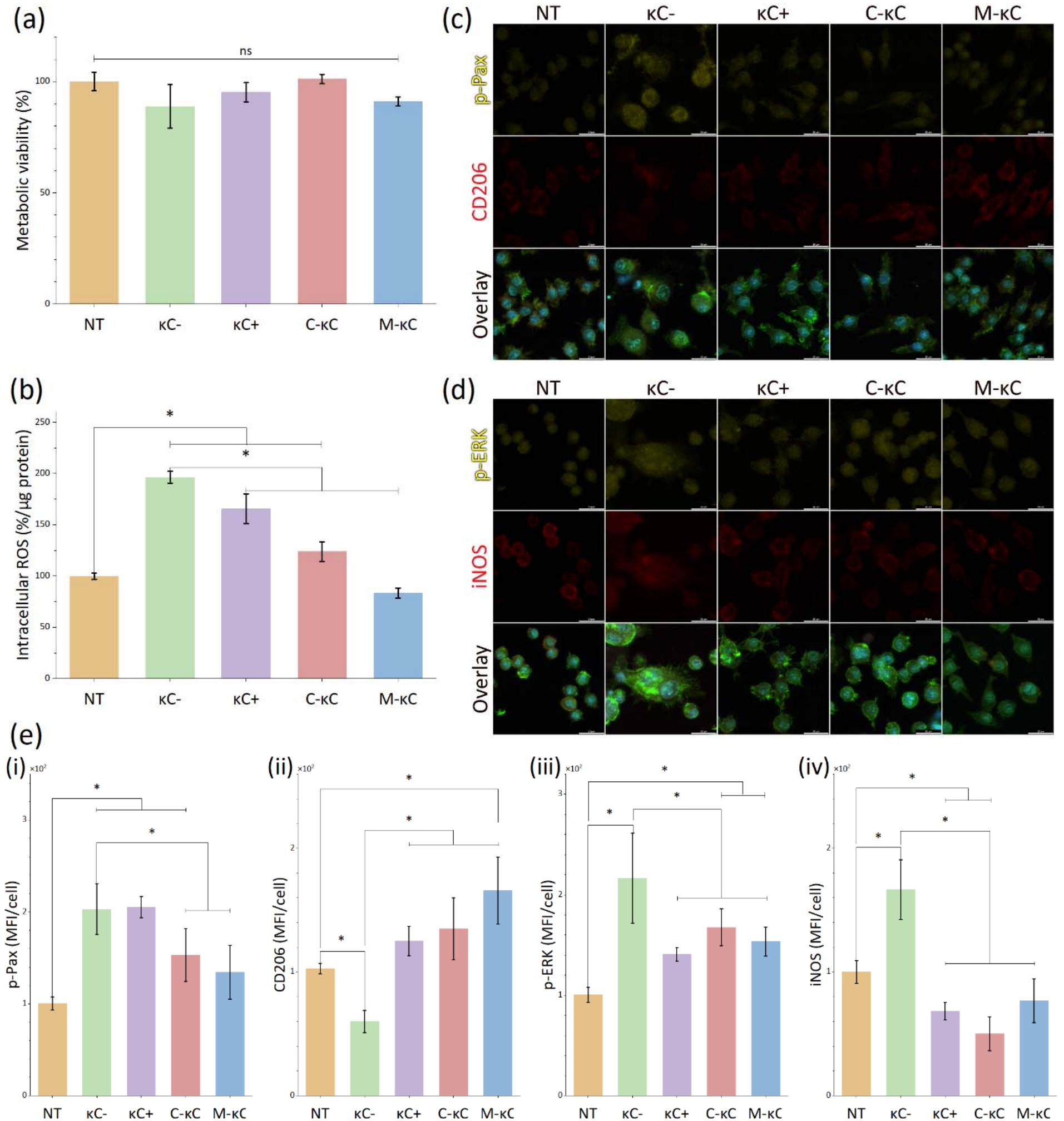
In-vitro TLR4 inhibition studies with murine macrophages. Treated groups include κC in the absence (κC−) or presence (κC+) of TLR4 inhibitor, and inhibitor-free untreated (NT) control, C-κC, and M-κC as comparative controls. (a) Relative metabolic viability showing insignificant change between groups; (b) intracellular reactive oxygen species (ROS) expression. Representative immunofluorescence images (c) p-pax (yellow), CD206 (red), actin (green), and Hoechst 33342 (blue); and (d) p-ERK (yellow), iNOS (red), actin (green), and Hoechst 33342 (blue). Scale bar 20 μm. (e) Quantitative mean fluorescence intensity (MFI) per cell observed from immunofluorescence (i) p-Pax, (ii) CD206, (iii) p-ERK, and (iv) iNOS. Collectively showing a substantial shift away from inflammatory phenotype seen in κC− towards an M2-like phenotype (with the use of TLR4 inhibitor) in κC+. A similar phenotype shift is observed with functionally modified κC.

Next, immunofluorescence studies of the samples were performed to examine p-ERK and p-Pax, markers associated with p44/42 MAPK (ERK1/2) signaling pathway and focal adhesion, respectively, together with CD206 and iNOS (Figure 4c,d) [29,30]. κC treatment (without TAK-242; κC-) resulted in significant upregulation of p-ERK, p-Pax, and iNOS, accompanied by downregulation of CD206, consistent with an inflammatory phenotype [31,32]. In contrast, TLR4 inhibition (κC+) resulted in elevated CD206 and reduced iNOS relative to both κC-, with CD206 also significantly elevated and iNOS reduced relative to NT (Figure 4e ii, iv), suggesting a shift to M2-like phenotype. Although, partial reduction in p-ERK was observed following TLR4 inhibition, both p-Pax and p-ERK remained significantly elevated relative to NT (Figure 4e i, iii). C-κC and M-κC-treated cells showed broadly similar trends, with reduced p-ERK and p-Pax relative to κC−, while both markers remained elevated relative to NT. CD206 expression was increased, whereas iNOS expression was reduced relative to NT, although the significance of individual comparisons varied (Figure 4e).

### Indirect co-culture with modified κC facilitates osteo-immunomodulation

In-vitro studies were further conducted with murine pre-osteoblast (MC3T3-E1) cells cultured within carrageenan-based bioinks (κC, C-κC, M-κC) and an alginate control (NT) to evaluate their impact on cell behavior and osteogenic differentiation (Figure 5). Each test group was cultured in their respective conditioned culture medium for differentiation studies (as described in Table S4).

**Figure 5:**
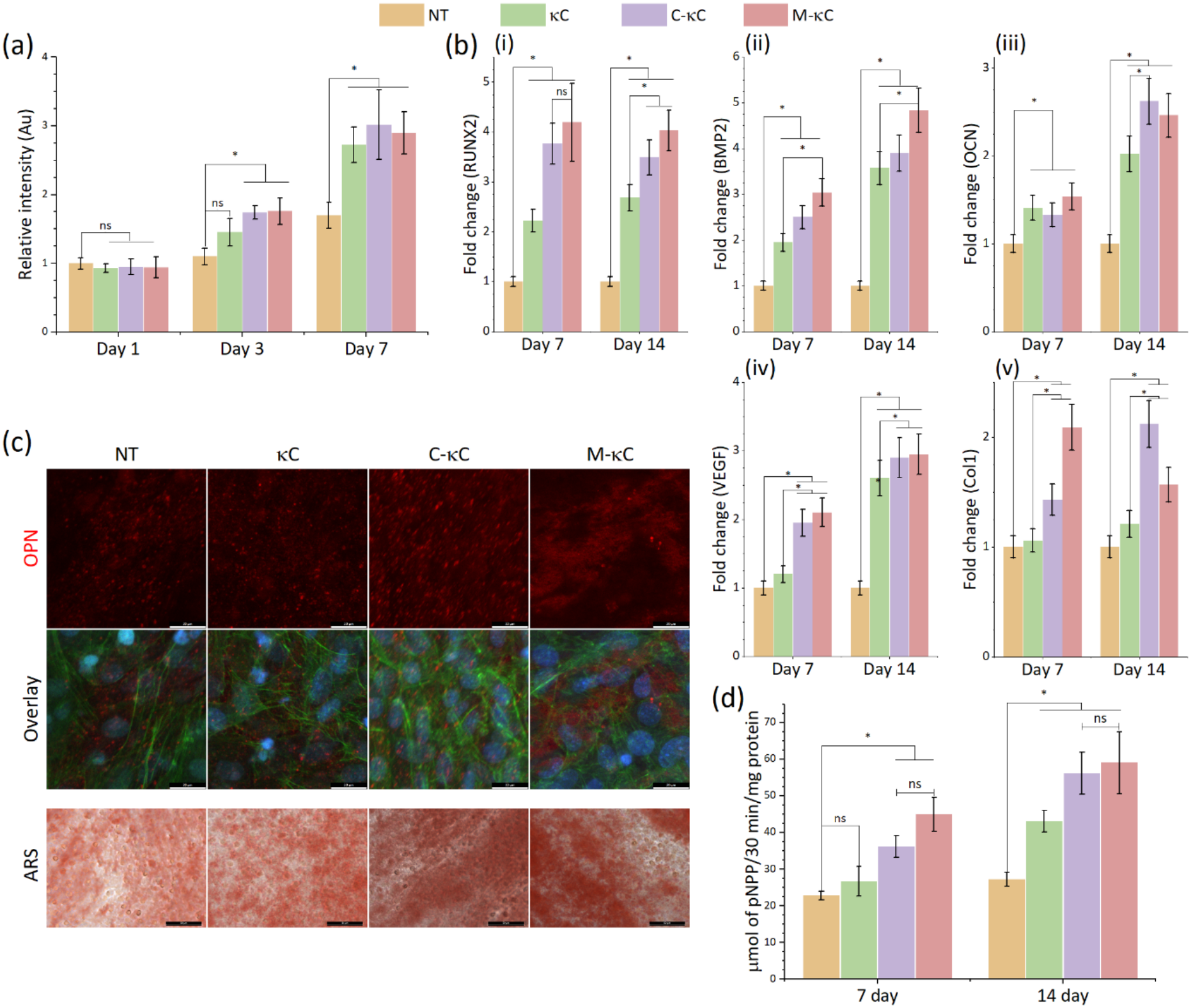
In-vitro osteogenic behaviour of functionally modified kappa carrageenan-based bioinks. (a) Relative metabolic activity observed from κC-based bioinks, showing high viability post print and accelerated proliferation for all treated samples. (b) Fold change from RT-qPCR for (i) early (RUNX2), (ii) mid (BMP2), and (iii) late stage (OCN) differentiation marker, in addition to matrix related markers (iv) Col1 and (v) VEGF. (c) Representative immunofluorescence images showing osteopontin (OPN, red), actin (green), and Hoechst 33342 (blue; scale bar = 20 μm); and alizarin red stain (ARS; scale bar 50 μm) for NT, κC, C-κC and M-κC bioinks. (d) Alkaline phosphatase (ALP) expression at Day 7 and Day 14. The results show that anti-inflammatory and pro-repair cytokines from incubation of macrophage cells with biopolymers, translates to significant osteogenic activity in functionalized κC bioinks.

All groups exhibited excellent cell viability (>93%) post printing (Figure 5a). Cell proliferation was assessed over 7 days, all carrageenan bioinks supported MC3T3-E1 proliferation, with a general trend of increasing cell numbers over time in all groups, including the NT control. By Day 3, cells in κC, C-κC, and M-κC bioinks showed significantly higher proliferation rates (1.4 ± 0.20, 1.7 ± 0.10, and 1.80 ± 0.19 times respectively) compared to the NT control. This trend continued through Day 7, where cells within the κC, C-κC, and M-κC bioinks demonstrated notably higher proliferation (twice) compared to the alginate control.

Gene expression analysis by RT-qPCR for key osteogenic markers was performed at Day 7 and Day 14 (Figure 5b i-v). Expression of the early osteogenic marker Runx2 was upregulated in all carrageenan bioinks compared to the NT control at both time points (Figure 5b i), with C-κC and M-κC treatments showing higher fold changes (3.8 ± 0.41 and 4.2 ± 0.78 at Day 7, respectively) than κC. Similar trends were observed for mid- and late-stage osteogenic markers (BMP2 and OCN), with M-κC consistently yielding the highest expression of BMP2 (at both Day 7 and 14), along with significant upregulation of OCN in C-κC and M-κC at Day 14 (relative to κC; Figure 5b ii-iii). Collagen Type 1 (Col 1) and VEGF expression were also increased in the carrageenan groups, particularly in C-κC and M-κC bioinks by Day 14 (Figure 5b iv-v).

In line with gene expression results, protein level production of alkaline phosphatase (ALP) was higher in cells cultured within the carrageenan bioinks compared to the NT control at both time points (Day 7 and Day 14, Figure 5d). By Day 14, M-κC and C-κC bioinks exhibited substantially higher ALP production (59.0 ± 8.4 and 56.2 ± 4.96 μmol/30 min/mg, respectively) than both the κC bioink and the NT control. An insignificant difference in ALP expression between C-κC and M-κC bioinks was observed.

Immunofluorescence staining for osteopontin (OPN), another protein associated with osteogenesis and mineralization, showed differential expression among the groups (Figure 5c and Figure S3a). Mean fluorescence intensity (MFI, normalised to cell count) indicated that OPN expression was elevated in cells within the carrageenan bioinks compared to the NT control, with the highest expression exhibited by M-κC bioink, followed by C-κC and κC. Notably, OPN in C-κC exhibited an organized, punctuated localization pattern as opposed to the relatively diffuse OPN distribution in M-κC. This spatial organization of OPN in C-κC likely reflects a distinct state of matrix maturation [33].

Finally, mineralization was evaluated by alizarin red staining (ARS) at Day 14 (Figure 5c and Figure S3b). Quantitative analysis also indicated increased mineralization in all carrageenan bioink groups compared to the NT control. An insignificant difference in mineralization between C-κC and M-κC bioinks was observed

### 2.3. In-vivo evaluation of biocompatibility and osteogenic potential

#### Divergent foreign body responses to modified κC

Insights into the immunogenic effect of chemical derivatization of κC were obtained through subcutaneous implantation of gel scaffolds, revealing distinct trajectories of the chronic FBR (Figure 6 and Figure S4). At Day 7, all groups displayed an acute inflammatory response typical of surgical implantation, characterized by cellular infiltration and early fibrous capsule formation. The positive control (PT), pristine κC, and C-κC groups exhibited dense aggregations of PMNs and mononuclear cells, whereas the M-κC group presented a comparatively moderated initial cellular infiltrate (Figure 6b Day 7).

**Figure 6:**
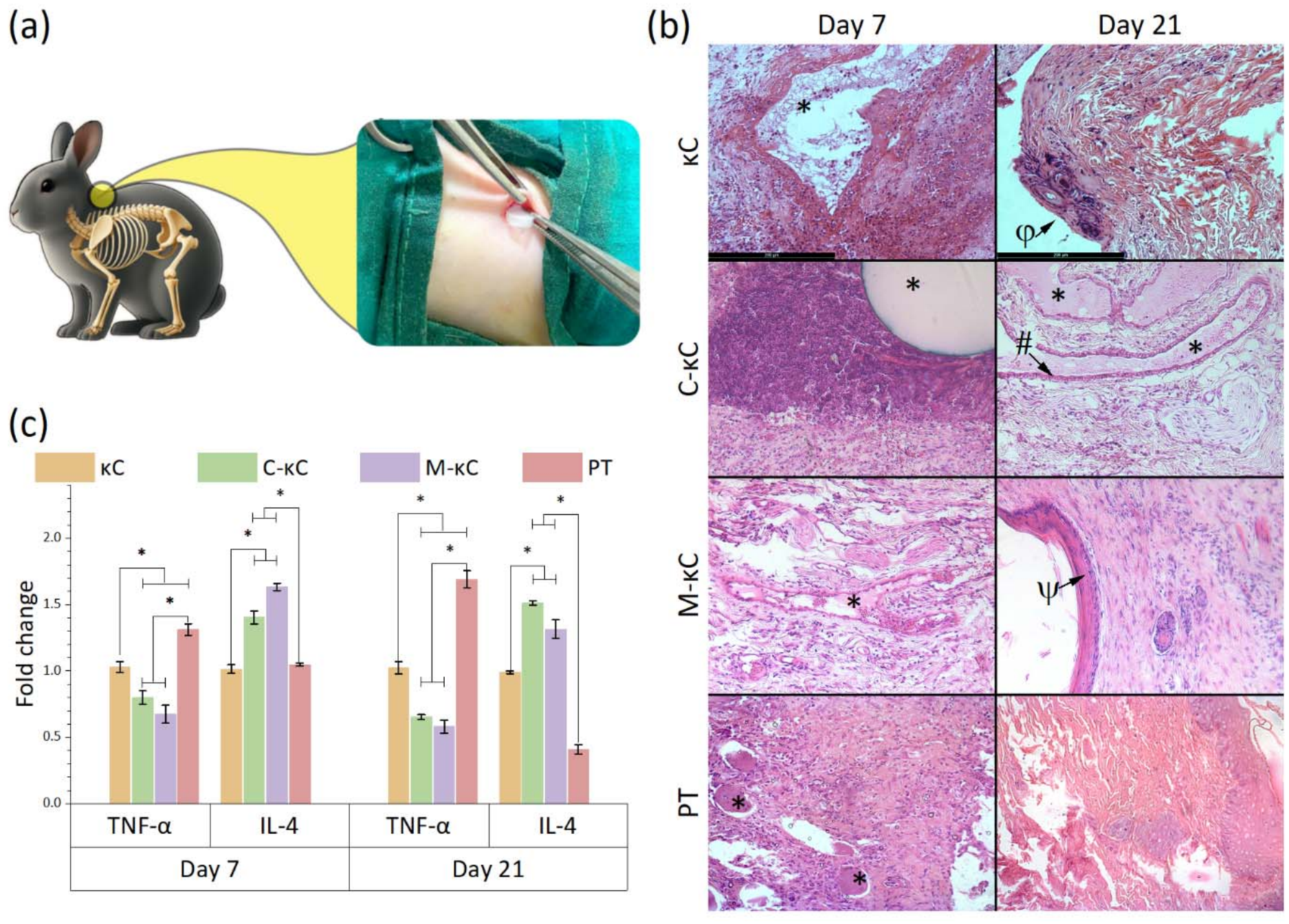
In-vivo subcutaneous implant of κC gel at the dorsal region of rabbit model. (a) Graphical representation of implant site and representative pictograph of surgical implantation of κC-based gel. (b) Representative micrographs of H&E-stained histological sections of κC gel, C-κC gel, M-κC gel, and positive control (PT; poly lactic-co-glycolic acid) at Day 7 and Day 21 (scale bar = 200 μm). Lower magnification micrographs are presented in Figure S4. On Day 7, all specimens exhibit varying degrees of inflammatory infiltration and signs of residual implant materials (labelled with *). However, on Day 21, a divergent response is observed. With κC exhibiting signs of ongoing inflammatory response and granulomatous aggregation (labelled φ). M-κC exhibited a dense fibrotic capsule (labelled ψ), albeit with a relatively stable and quiescent morphology. C-κC, in contrast, exhibited loose connective tissue, vascularization and a basophilic cellular lining near the implant boundary (labelled as #), indicative of tissue repair and remodeling. Ongoing fibrous growth and the cystic changes were presented by the control specimen (PT). (c) Fold changes in expression of TNF-α and IL-4 genes relative to κC group, showing significant downregulation of inflammation associated TNF-α and upregulation of IL-4 in both C-κC and M-κC at all time points. Highest IL-4 is observed with C-κC at Day 21.

By Day 21, distinct chronic FBR pathways emerged (Figure 6b Day 21). The PT control demonstrated a persistent, aggressive inflammatory response with cystic voids, tissue debris, and disorganized fibrous encapsulation. Pristine κC exhibited a morphology consistent with chronic FBR, presenting a fibrous capsule (Figure S4 Day 21) and persistent low-grade inflammation at the interface, evidenced by the formation of a granuloma-like cellular aggregate (Figure 6b Day 21 κC).

Functional modification of κC altered this outcome. M-κC promoted a quiescent FBR, characterized by a mature, highly organized, and dense collagenous capsule (Figure 6b Day 21 M-κC). The inflammatory activity was confined primarily to a distinct cellular layer apposed to the interface, accompanied by reduced broader inflammatory infiltrates compared to control groups. Conversely, the C-κC group lacked a defined fibrous capsule (Figure 6b Day 21 C-κC). Instead, the interface featured an intense basophilic cellular lining comprising both mononuclear and multinucleated cells. The surrounding region showed infiltration by loose, vascularized granulation-like tissue rather than dense scar formation, indicating ongoing infiltration and remodeling rather than static isolation. Figure S4 presents lower magnification composite micrographs of these histological sections.

Gene expression profiles from the histological sections were also evaluated (as shown in Figure 6c). Relative to κC, significant downregulation of TNF-α and upregulation of IL-4 was observed in both C-κC and M-κC at all time points. The highest IL-4 expression was observed with C-κC at Day 21, consistent with its morphological presentation at this time point. Conversely, the highest expression of TNF-α was observed with PT at Day 21, followed by κC, in accordance with the inflammatory features observed in the histological sections.

### Modified κC facilitates bone–implant integration in-vivo

Next, in-vivo performance of carrageenan-based bioinks (κC, C-κC, and M-κC) towards promoting bone regeneration was assessed in a rabbit lateral distal femoral condylar defect model over a 60-day period, (Figure 7). After scaffold implantation, animals received close post-operative monitoring. The successful recovery of test animals and absence of adverse events throughout the experimental trial indicated the biological compatibility and host tissue acceptance of all biomaterials.

**Figure 7:**
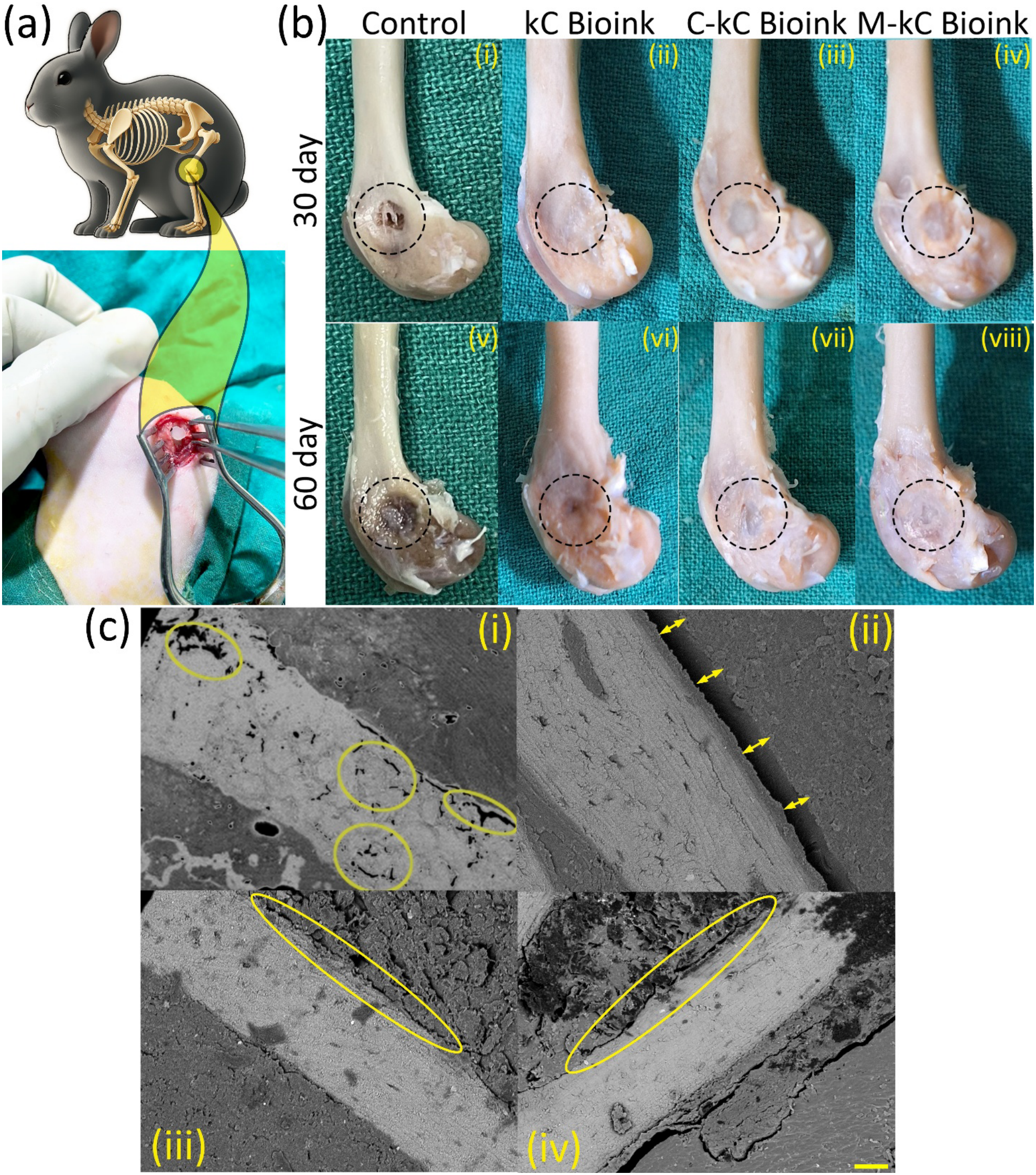
In-vivo bone scaffold implantation in rabbit femoral condyle bone. (a) Graphical representation of implant site and representative pictograph of κC-based scaffold during surgical implantation. (b) i-viii Representative gross images of bone samples: negative control (left), κC bioink, C-κC bioink, and M-κC bioink (right) from specimen harvested at 30-days and 60-days post implantation (black dotted circle: implanted bioinks). (c) Field emission scanning electron microscopy (FE-SEM) images (i) control, (ii) κC bioink, (iii) C-κC bioink, and (iv) M-κC bioink (scale bar 33 μm). Micrographs exhibit robust interface with C-κC bioink, both fully and partially mineralized domains with M-κC bioink, and poorly integrated κC bioink (indicated by yellow arrows). Yellow circles indicate defects at or near the interface.

Radiographs at Day 0 confirmed the standardized placement of all bioink scaffolds within the condylar defects, with all formulations displaying similar initial radiolucency (Figure S5 i–iv). The negative control group showed a clearly defined, empty defect. By Day 30, initial signs of osseous regeneration were visible across all bioink-treated groups, characterized primarily by increased radiopacity at the defect margins (Figure 7b i-iv, Figure S5 v–viii). Complete transcortical bridging was not evident in any group at this time point, mirroring the partial fill observed in gross morphological assessments (Figure 7b ii–iv). Control defects remained largely empty with minimal marginal change.

On Day 60, divergent healing patterns were observed among the test groups. The κC specimens exhibited irregular external callus formation with limited internal radiopacity, corresponding to a visibly recessed defect in gross morphology (Figure 7b vi, Figure S5 x). In contrast, both C-κC and M-κC groups demonstrated advanced regeneration, with substantial internal defect fill and radiodensity approaching that of the adjacent cancellous bone (Figure S5 xi, xii). Gross observations for these two groups confirmed extensive defect closure, outperforming to the κC and control groups (Figure 7b vii, viii). The negative controls showed minimal spontaneous repair throughout the study period.

The quality of tissue integration at the host bone-material interface was evaluated 60 days post-implantation using field emission scanning electron microscopy (FE-SEM, Figure 7c). The untreated control defect failed to bridge the host bone, leaving a wide, discontinuous fissure filled with a porous, unorganized matrix (indicated by yellow circles, Figure 7c i). The κC group exhibited poor integration, characterized by a distinct fissure and a smooth, linear host-bone boundary (indicated by yellow arrows, Figure 7c ii). In the M-κC group, partial integration was observed. The interface was non-uniform, with localized areas of direct contact interspersed with residual fissures and a more irregular boundary than that of the κC group. In contrast, superior integration was evident in the C-κC group (Figure 7c iii). The interface was characterized by a complex, highly interdigitated morphology with direct and intimate apposition between the host bone and newly formed tissue. This boundary was largely continuous, with no discernible intervening low-density layer.

Histological analysis using H&E and Masson’s Trichrome staining (Figure S6a) was conducted to qualitatively confirm the nature of the radiopaque tissue. H&E sections of C-κC treated defects verified the presence of vital new bone, characterized by osteocytes within lacunae and organized trabecular architecture, rather than dystrophic calcification of the hydrogel matrix. Masson’s Trichrome staining further corroborated this, revealing dense, organized collagen deposition bridging the defect in the C-κC group, contrasting with the predominantly fibrous tissue observed in the κC and control groups (Figure S6b). While these findings establish the critical role of FBR modulation in enabling osseous integration, a comprehensive histomorphometric and molecular analysis of the long-term remodeling kinetics is reserved for a subsequent follow-up study.

Histological analysis of various soft tissues and evaluation of scaffold biocompatibility were also conducted to assess the systemic impact and local tissue response to the implanted carrageenan-based bioinks. H&E staining of soft tissue sections from animals treated with different bioinks (Figure S7) revealed varying degrees of response in the liver, cardiac tissue, kidney, and spleen. In the liver, all bioink-treated sections displayed mild fatty changes and inflammatory cell infiltration (Figure S7a i-iv). This infiltration appeared more pronounced in the κC bioink (mononuclear cells) and C-κC bioink (polymorphonuclear cells) groups compared to the control. Additionally, κC and C-κC bioink samples exhibited mild degenerative changes in hepatocytes and minimal sinusoidal dilation, while control tissue sections maintained normal sinusoidal and hepatocyte arrangement.

Examination of cardiac tissue (Figure S7b i-iv) from the κC bioink-treated group showed mild inflammatory cell infiltration and degenerative changes in cardiac myocytes. Conversely, cardiac sections from other bioink-treated groups and controls presented normal myocyte morphology.

Kidney tissue sections (Figure S7c i-iv) from the κC bioink group displayed moderate focal tubular necrosis in the medulla and mild cortical infiltration. C-κC bioink-treated samples exhibited swelling of tubular epithelial cells and tubular dilation. Kidney samples from M-κC bioink and control groups appeared normal.

Analysis of spleen sections (Figure S7d i-iv) from distinct groups revealed normal distribution of white and red pulp and normal lymphocyte density in the periarteriolar lymphoid sheaths (PALS) across most groups. However, spleen sections from M-κC bioink-treated animals showed pigmentation, macrophage presence, and reduced white pulp density. Overall, the absence of severe pathological alterations supports the systemic biocompatibility of the bioink scaffolds.

## 3. Discussion

This study investigated the effect of chemical derivatization of κC towards modulation of innate immune recognition, particularly through the attenuation of TLR4 signaling axis to promote osteogenic activity. Two functionalized derivatives, C-κC and M-κC, were evaluated using a previously established ‘TRICE’ bioink platform [24]. Their physio-chemical characteristics and subsequent biological impact were analyzed across in-vitro and in-vivo systems to establish a structure–immunomodulation–repair axis.

Spectroscopic analyses confirmed successful etherification and esterification of κC with carboxymethyl and methacryloyl groups, respectively. FT-IR spectra exhibited broadening and intensification in the sulfate ester and glucosidic stretching region, along with the emergence of new carbonyl peaks in both C-κC and M-κC samples. Moreover, characteristic peaks of κC, albeit broadened, were preserved in the chemical derivatives. These features were consistent with successful grafting of functional groups onto the κC backbone. NMR spectroscopy further validated these substitutions, revealing DoS of approximately 41% and 36% for C-κC and M-κC, respectively. The presence of new methyl (for both C-κC and M-κC) and vinyl peaks in M-κC along with modifications in the anomeric region across both derivatives suggested significant, though controlled, alterations to the polysaccharide backbone. The strong suppression of the anomeric G1 signal indicates suggests preferential substitution on the G-unit, accompanied by conformational reorganization of the polysaccharide backbone.

Zeta potential measurements indicated a progressive reduction in surface charge from κC to C-κC and M-κC. The sulfate groups in κC are strongly acidic, resulting in highly negative ζ-potentials. However, the bulkier functional groups introduce electrostatic shielding, partially masking the charged sulfate groups and effectively reducing the measured zeta potential. This reduction is of mechanistic relevance, as PRRs such as TLR4 exhibit high sensitivity to electrostatic surface properties [15,34]. Furthermore, increased water contact angles in the functionalized polymers suggested a shift toward greater hydrophobicity, which may alter protein adsorption and subsequent cell–material interactions [21,35].

κC is known to undergo thermal degradation, including polymer degradation and de-sulfation [36]. Such degradation negatively impacts gelling behavior and viscosity, likely accelerating the degradation rate of κC gels under physiological conditions. The preservation of M_w_ across biopolymers confirms minimal thermal degradation. The presence of side groups on κC was another factor influencing their gelling and degradation behaviour. Indeed, the gel strength of κC based gels were significantly reduced due to functionalization (more for C-κC than M-κC), resulting in increased swelling and the fastest degradation of C-κC gels (followed by M-κC and then κC gels).

However, when used as a component in the TRICE bioinks, the contribution of κC-based biopolymers to the physical properties of the bioinks was significantly diminished, thereby resulting is minimal variation of physical properties across κC, C-κC, and M-κC bioinks. Despite the chemical changes, molecular weight and rheological properties remained largely unchanged, potentially minimizing the confounding results in downstream biological assays arising from divergent degradation and mechanical behaviour.

In-vitro assessments using RAW264.7 macrophages revealed that polymer chemistry significantly influenced immune response profiles. Proliferation assays indicated that M-κC supported higher macrophage viability than κC and C-κC, although all samples exhibited acceptable biocompatibility.

M-κC markedly suppressed TLR4 expression, ROS, nitrite, and pro-inflammatory cytokines (IL-1β, TNF-α), aligning with a reduced M1 phenotype. These effects are consistent with reduced PRR activation, potentially due to altered electrostatic interactions and steric hindrance at the polymer–cell interface [20,35]. Notably, this suppression extended to downstream effectors, with iNOS expression being lowest in M-κC, reinforcing the shift away from an M1 phenotype.

Concurrently, markers associated with M2-like anti-inflammatory behaviour were upregulated. Gene expression analysis revealed increased levels of Arg1, IL-10, and IL-1RA in both C-κC and M-κC-treated macrophages; immunofluorescence imaging further confirmed higher CD206 expression in M-κC compared to C-κC and κC. The authors hypothesize that κC functionalization reduces pro-inflammatory responses in RAW264.7 cells by altering material surface properties, decreasing oxidative stress, and promoting M2 macrophage polarization through alternative receptor engagement pathways, which in turn are anticipated to support osteogenic signaling [21,37].

The inclusion of Ly6C analysis added a critical layer of interpretive depth. While iNOS and CD206 represent terminal polarization states, Ly6C identifies recruitment and lineage commitment of macrophages. Elevated Ly6C expression in κC and LPS-treated groups corresponded to a Ly6C^hi^ pro-inflammatory bias. Reduced Ly6C expression in M-κC, and to a lesser extent in C-κC, indicated a shift toward reparative (Ly6C^lo^) macrophage states [38]. This supports the conclusion that polymer chemistry affects both polarization and the cellular phenotype, thereby influencing the immune landscape in a more comprehensive manner.

To gain further mechanistic insight into the observed macrophage responses to κC and its derivatives, TLR4 inhibition studies were performed. In κC−, upregulation of p-ERK, p-Pax, and iNOS, accompanied by downregulation of CD206, was observed, consistent with an inflammatory macrophage phenotype [31]. In contrast, TLR4 inhibition resulted in an M2-like shift in κC+ cells, characterized by increased CD206 and reduced iNOS, while p-Pax and p-ERK remained elevated relative to NT. These findings suggest that κC may possess an underlying capacity to support a pro-reparative phenotype that is masked by its TLR4-associated inflammatory activity. The persistent elevation of p-Pax and p-ERK further suggests a potential contribution of focal-adhesion-associated and ERK-mediated signaling to this pro-reparative response [39–42]. Although this mechanism has not previously been examined in macrophages in the context of κC, previous studies in bone-related systems have reported κC-associated enhancement of focal adhesion and osteogenic responses [43,44]. Notably, C-κC- and M-κC-treated macrophages exhibited a phenotype and signaling profile that is broadly similar to κC+. Given the observed attenuation of TLR4 expression and broader inflammatory signaling following chemical functionalization, together with the stereochemical changes associated with κC derivatization, we hypothesize that a similar inhibition of TLR4 signaling contributes to the pro-reparative phenotypes observed with C-κC and M-κC.

The osteogenic differentiation studies of murine pre-osteoblasts in co-culture conditions consistently revealed elevated expression of osteogenic markers with both C-κC and M-κC (relative to κC and NT), including OPN, ALP, mineralization, and gene expression of Runx2, BMP, and OCN (Figure 5 and Figure S3). Although relatively higher expressions were observed with M-κC at both time points, no significant differences were observed between C-κC and M-κC for any marker except OPN. Notably, OPN in C-κC exhibited an organized, punctuate localization pattern as opposed to the relatively diffuse OPN distribution in M-κC. Given that OPN has been reported to accumulate at collagen-associated mineralization foci in differentiating MC3T3-E1 cultures [33] the localized OPN pattern in C-κC may be associated with more mature organization of OPN within the mineralizing matrix. Thus, the higher OPN intensity in M-κC does not necessarily indicate a more advanced differentiation state, particularly in the absence of significant differences in other osteogenic markers. Nevertheless, these findings suggest that the TL4^lo^, Ly6c^lo^ and CD206^+^ cytokine environment created by κC functionalization fosters enhanced osteogenesis in-vitro.

However, the in-vivo structural outcomes revealed a more nuanced outcome, where favorable in-vitro activity, did not translate equivalently to in-vivo integration. The FE-SEM observations of un-decalcified samples at the bone interface analysis provided critical insights (Figure 7). Pristine κC-based group failed to integrate, evidenced by a distinct fissure and an abrupt cessation of the electron-dense phase at the host-bone boundary. In contrast, C-κC demonstrated superior structural integration, characterized by a complex, interdigitated morphology and a contiguous transition of the electron-dense phase at the interface. This outcome aligned with its advanced radiographic closure (Figure S5). The M-κC group achieved only partial, non-uniform integration despite its favourable in-vitro responses. This observation is consistent with the residual voids seen in radiographic analysis and suggests that the broader host-material engagement in-vivo, not just in-vitro paracrine signaling, may be an important determinant to regenerative success.

The subcutaneous implantation model provided the mechanistic explanation for these divergent outcomes (Figure 6 and Figure S4). Chemical derivatization of κC was found to dictate the chronic FBR, steering it towards either isolation or integration. Pristine κC elicited a classic chronic FBR, resulting in fibrous encapsulation and persistent inflammation; this "walling off" response in-vivo correlates with the interfacial gap seen in the bone defect.

M-κC, while immunosuppressive in-vitro, induced a quiescent FBR in-vivo, representing an “immune silencing” response [45]. This response was characterized by a mature, highly organized collagenous capsule and a confined cellular layer, indicating stable isolation rather than active remodeling. While effective for damping acute inflammation, current osteoimmunology paradigms suggest that indiscriminate suppression of early inflammatory signals can be detrimental to de-novo tissue formation [22,23]. M-κC likely creates a relative “signaling void” at the implant interface, limiting the initial inflammatory and reparative cues requisite for the recruitment of downstream progenitor cells [46,47]. Consequently, this “immune evasion” and subsequent encapsulation likely acts as a physical barrier, limiting host cell infiltration and explaining the limited integration observed in the bone defect.

C-κC, by contrast, bypassed stable encapsulation. It promoted a "constructive" inflammatory response, characterized by the elevated IL-4 gene expression, absence of a dense capsule, a basophilic cellular lining comprising mononuclear and PMN cells, and infiltration by vascularized granulation-like tissue. This active engagement represents an “immune dialogue” [45]. By maintaining a permissive microenvironment, C-κC is likely to preserve the critical signals required for cellular recruitment while preventing chronic inflammation, a balance necessary for vascularized bone formation [46]. This active engagement appears to facilitate implant material remodeling and replacement, creating the necessary conditions for the contiguous osseointegration observed through electron microscopy.

These findings demonstrate that immunosuppression alone is insufficient for functional tissue integration. While M-κC minimized inflammatory signaling, its in-vivo response was associated with fibrous encapsulation. Literature indicates that the absence of early priming cytokines may disrupt the recruitment of specific macrophage subsets, such as Tie2^+^ chaperones, which are essential for coordinating vascular anastomosis [48]. Without this guidance, effective matrix integration may be compromised. Conversely, C-κC triggered a controlled immune response that supported timely cell recruitment and matrix integration: a regenerative cascade resembling the endogenous wound healing [49].

Overall, the targeted functionalization of κC backbone through etherification or esterification enables precise tuning of innate immune interactions and regenerative outcomes. Both C-κC and M-κC modulated TLR4-mediated signaling and macrophage behavior while preserving the bioink’s mechanical and rheological properties. This tunability modulated the host-material responses across multiple biological scales: molecular (TLR4 engagement), cellular (macrophage phenotype and inflammatory signaling), and tissue (osteogenesis and matrix remodeling) levels.

While these findings establish the critical role of FBR modulation in enabling osseous integration, a comprehensive histomorphometric and molecular analysis of the long-term remodeling kinetics is reserved for a subsequent follow-up study. Future efforts will also focus on incorporating complementary biological cues to further enhance the osteo-immunomodulatory response towards directing efficient bone healing.

## 4. Conclusion

This study demonstrates that strategic chemical derivatization of κC can modulate innate immune recognition pathways, thereby improving its tissue regenerative outcomes.

By introducing carboxymethyl (C-κC) and methacryloyl (M-κC) functional groups, κC’s immune interactions, particularly TLR4-mediated signaling axis, were altered without significantly affecting its mechanical or degradation properties. These enabled the formulation of bioinks that maintained printability while selectively tuning host responses.

M-κC exhibited increased hydrophobicity and stereochemical changes and was associated with reduced TLR4 expression and downstream inflammatory markers in-vitro. In contrast, C-κC exhibited a mixed immunological response, showing partial reduction of inflammatory markers along with upregulation of markers associated with pro-repair phenotypes. Nevertheless, bioinks incorporating either material enhanced osteogenic activity relative to pristine κC in-vitro. Moreover, C-κC appeared to foster relatively mature osteopontin deposition in the mineralizing matrix. Furthermore, mechanistic exploration employing TLR4 inhibition studies suggested that κC may possess an underlying capacity to support a pro-reparative phenotype that is masked by its TLR4-associated inflammatory activity. This finding provides a mechanistic framework in which attenuation of TLR4-associated inflammation following κC functionalization may permit the emergence of pro-reparative signaling.

However, in-vivo performance revealed a more nuanced picture. While M-κC achieved bone formation, it was characterized by partial, non-uniform integration and fibrous encapsulation, likely due to its hydrophobicity and a “signaling void” resulting from limited early immune engagement. C-κC, through its “immune dialogue” facilitated effective osseointegration and active tissue remodeling in both intraosseous and subcutaneous models. Pristine κC remained pro-inflammatory and poorly integrated across all settings.

Functional recovery was supported by C-κC’s ability to elicit a transient, remodeling-associated immune response, consistent with the early phase of physiological wound healing. Its chemical derivatization influenced immune interactions across molecular (TLR4 signaling), cellular (macrophage polarization), and tissue (osseointegration and FBR trajectory) levels. These results demonstrate that defined structural changes to the polymer backbone can direct immunoinstructive behavior. C-κC, in particular, represents a scalable, extrusion bioprinting-compatible material that promotes immune-guided bone repair, without the need for soluble, exogenous growth factors.

Overall, this study highlights that selective modulation of immune responses, rather than broad immunosuppression, is critical for effective tissue regeneration, providing a foundational framework for the rational design of next-generation biomaterials that interact productively with the host immune system.

## 5. Acknowledgments

The authors gratefully acknowledge the Centre for Research and Applications in Fluidic Technologies (CRAFT), University of Toronto for their generous provision of in-vitro experimentation facilities. We extend our sincere thanks to Joydeep Das for his valuable support in the preparation of the graphical abstract (Scheme 1). Additionally, we would like to recognize BioRender.com for their contribution in the creation of figures (Figure 2 and Figure 3) used in this publication.

## 7. Declaration of generative AI and AI-assisted technologies

During the preparation of this work, the authors used LLMs, such as ChatGPT and Gemini to improve the flow of the text and proofreading. After using this tool or service, the authors reviewed and edited the content as needed and take full responsibility for the content of the publication.

## 8. Supplementary information

Supplemental information associated with this article (comprising materials and methods, supplementary tables, and figures) can be found in the online version of this article. 9.

## References

[1] N.K. Karamanos, Z. Piperigkou, A.D. Theocharis, H. Watanabe, M. Franchi, S. Baud, S. Brézillon, M. Götte, A. Passi, D. Vigetti, S. Ricard-Blum, R.D. Sanderson, T. Neill, R. V. Iozzo, Proteoglycan chemical diversity drives multifunctional cell regulation and therapeutics, Chem. Rev. 118 (2018) 9152–9232. 10.1021/acs.chemrev.8b00354.

[2] R. Hua, Y. Han, Q. Ni, R.J. Fajardo, R. V. Iozzo, R. Ahmed, J.S. Nyman, X. Wang, J.X. Jiang, Pivotal roles of biglycan and decorin in regulating bone mass, water retention, and bone toughness, Bone Res. 13 (2025) 2. 10.1038/s41413-024-00380-2.

[3] W. Lin, X. Zhu, L. Gao, M. Mao, D. Gao, Z. Huang, Osteomodulin positively regulates osteogenesis through interaction with BMP2, Cell Death Dis. 12 (2021) 147. 10.1038/s41419-021-03404-5.

[4] A. Kasarinaite, J. Ou, K. Chen, D. Peng, W. Jia, C. Ding, W. Huang, D.C. Hay, Y. Chen, Glycosaminoglycans in tissue regeneration: Insights into glycobiology and their biomedical application, Bioact. Mater. 60 (2026) 320–337. 10.1016/j.bioactmat.2025.12.034.

[5] L. Su, Y. Feng, K. Wei, X. Xu, R. Liu, G. Chen, Carbohydrate-Based Macromolecular Biomaterials, Chem. Rev. 121 (2021) 10950–11029. 10.1021/acs.chemrev.0c01338.

[6] A. Jafari, M. Farahani, M. Sedighi, N. Rabiee, H. Savoji, Carrageenans for tissue engineering and regenerative medicine applications: A review, Carbohydr. Polym. 281 (2022) 119045. 10.1016/j.carbpol.2021.119045.

[7] J. Dinoro, M. Maher, S. Talebian, M. Jafarkhani, M. Mehrali, G. Orive, J. Foroughi, M.S. Lord, A. Dolatshahi-Pirouz, Sulfated polysaccharide-based scaffolds for orthopaedic tissue engineering, Biomaterials 214 (2019) 119214. 10.1016/j.biomaterials.2019.05.025.

[8] C. Winter, R. Edwin, G. Nuss, Carrageenin-induced edema in hind paw, Exp. Biol. Med. 3 (1962) 544–547.

[9] A.W. Thomson, E.F. Fowler, Carrageenan: a review of its effects on the immune system, Agents Actions 11 (1981) 265–273. 10.1007/BF01967625.

[10] A.H. Lopes, R.L. Silva, M.D. Fonseca, F.I. Gomes, A.G. Maganin, L.S. Ribeiro, L.M.M. Marques, F.Q. Cunha, J.C. Alves-Filho, D.S. Zamboni, N.P. Lopes, B.S. Franklin, A. Gombault, F.S. Ramalho, V.F.J. Quesniaux, I. Couillin, B. Ryffel, T.M. Cunha, Molecular basis of carrageenan-induced cytokines production in macrophages, Cell Commun. Signal. 18 (2020) 141. 10.1186/s12964-020-00621-x.

[11] G.T. İlhan, G. Irmak, M. Gümüşderelioğlu, Microwave assisted methacrylation of Kappa carrageenan: A bioink for cartilage tissue engineering, Int. J. Biol. Macromol. 164 (2020) 3523– 3534. 10.1016/j.ijbiomac.2020.08.241.

[12] I.J. Das, T. Bal, Exploring carrageenan: From seaweed to biomedicine—A comprehensive review, Int. J. Biol. Macromol. 268 (2024) 131822. 10.1016/j.ijbiomac.2024.131822.

[13] M. Ataie, J. Nourmohammadi, E. Seyedjafari, Carboxymethyl carrageenan immobilized on 3D-printed polycaprolactone scaffold for the adsorption of calcium phosphate/strontium phosphate adapted to bone regeneration, Int. J. Biol. Macromol. 206 (2022) 861–874. 10.1016/j.ijbiomac.2022.03.096.

[14] D. Li, M. Wu, Pattern recognition receptors in health and diseases, Signal Transduct. Target. Ther. 6 (2021) 291. 10.1038/s41392-021-00687-0.

[15] M. Li, J. Wen, X. Huang, Q. Nie, X. Wu, W. Ma, S. Nie, M. Xie, Interaction between polysaccharides and toll-like receptor 4: Primary structural role, immune balance perspective, and 3D interaction model hypothesis, Food Chem. 374 (2022) 131586. 10.1016/j.foodchem.2021.131586.

[16] C. Hou, L. Chen, L. Yang, X. Ji, An insight into anti-inflammatory effects of natural polysaccharides, Int. J. Biol. Macromol. 153 (2020) 248–255. 10.1016/j.ijbiomac.2020.02.315.

[17] I. Francos-Quijorna, M. Sánchez-Petidier, E.R. Burnside, S.R. Badea, A. Torres-Espin, L. Marshall, F. de Winter, J. Verhaagen, V. Moreno-Manzano, E.J. Bradbury, Chondroitin sulfate proteoglycans prevent immune cell phenotypic conversion and inflammation resolution via TLR4 in rodent models of spinal cord injury, Nat. Commun. 13 (2022) 2933. 10.1038/s41467-022-30467-5.

[18] E.G. Popa, P.P. Carvalho, A.F. Dias, T.C. Santos, V.E. Santo, A.P. Marques, C.A. Viegas, I.R. Dias, M.E. Gomes, R.L. Reis, Evaluation of the in vitro and in vivo biocompatibility of carrageenanbased hydrogels, J. Biomed. Mater. Res. - Part A 102 (2014) 4087–4097. 10.1002/jbm.a.35081.

[19] M. Sumathra, M. Rajan, R. Amarnath Praphakar, N. Marraiki, A.M. Elgorban, In Vivo Assessment of a Hydroxyapatite/κ-Carrageenan-Maleic Anhydride-Casein/Doxorubicin Composite-Coated Titanium Bone Implant, ACS Biomater. Sci. Eng. 6 (2020) 1650–1662. 10.1021/acsbiomaterials.9b01750.

[20] N. Su, C. Villicana, F. Yang, Immunomodulatory strategies for bone regeneration: A review from the perspective of disease types, Biomaterials 286 (2022) 121604. 10.1016/j.biomaterials.2022.121604.

[21] Y. Wang, H. Zhang, Y. Hu, Y. Jing, Z. Geng, J. Su, Bone Repair Biomaterials: A Perspective from Immunomodulation, Adv. Funct. Mater. 32 (2022). 10.1002/adfm.202208639.

[22] Z. Chen, T. Klein, R.Z. Murray, R. Crawford, J. Chang, C. Wu, Y. Xiao, Osteoimmunomodulation for the development of advanced bone biomaterials, Mater. Today 19 (2016) 304–321. 10.1016/j.mattod.2015.11.004.

[23] C. Liang, J. Guo, W. Qiao, S.J. Lee, Spatiotemporal immunomodulation with programmable biomaterials to promote musculoskeletal tissue regeneration, Bioact. Mater. 62 (2026) 202–228. 10.1016/j.bioactmat.2026.02.020.

[24] T. Gupta, P. Rath, V. Pakharenko, A. Vyas, L. Hofsass, A. Jalali, S.K. Nandi, E.D. Sone, S.B. Ghosh, S. Bandhyopadhyay-Ghosh, M. Sain, Bioinspired thermoreversible bioink orchestrates focal adhesion-dependent osteogenesis, Trends Biotechnol. (2025). 10.1016/j.tibtech.2025.09.007.

[25] S. Abbasi-Ravasjani, H. Seddiqi, A. Moghaddaszadeh, M.E. Ghiasvand, J. Jin, E. Oliaei, R.G. Bacabac, J. Klein-Nulend, Sulfated carboxymethyl cellulose and carboxymethyl κ-carrageenan immobilization on 3D-printed poly-ε-caprolactone scaffolds differentially promote pre-osteoblast proliferation and osteogenic activity, Front. Bioeng. Biotechnol. 10 (2022) 1–21. 10.3389/fbioe.2022.957263.

[26] L.Y.C. Madruga, R.M. Sabino, E.C.G. Santos, K.C. Popat, R. de C. Balaban, M.J. Kipper, Carboxymethyl-kappa-carrageenan: A study of biocompatibility, antioxidant and antibacterial activities, Int. J. Biol. Macromol. 152 (2020) 483–491. 10.1016/j.ijbiomac.2020.02.274.

[27] S.M. Mihaila, A.K. Gaharwar, R.L. Reis, A.P. Marques, M.E. Gomes, A. Khademhosseini, Photocrosslinkable kappa-carrageenan hydrogels for tissue engineering applications, Adv. Healthc. Mater. 2 (2013) 895–907. 10.1002/adhm.201200317.

[28] P.A. Comeau, T. Willett, An Alternative Approach to the Surface Methacrylation of Non-stoichiometric Hydroxyapatite Nanoparticles for Use in Bone-Inspired Composites, Front. Mater. 6 (2019). 10.3389/fmats.2019.00263.

[29] C.E. Turner, Paxillin interactions, J. Cell Sci. 113 (2000) 4139–4140. 10.1242/jcs.113.23.4139.

[30] D.M. Owens, S.M. Keyse, Differential regulation of MAP kinase signalling by dual-specificity protein phosphatases, Oncogene 26 (2007) 3203–3213. 10.1038/sj.onc.1210412.

[31] V. Khotina, M.B. Ekta, A. Lee, E. Ponomarchuk, V. Sukhorukov, Potential involvement of perk in the activation and regulation of inflammatory pathways in macrophages: Possible role of ER stress in atherogenesis, Atherosclerosis 395 (2024) 117675. 10.1016/j.atherosclerosis.2024.117675.

[32] O.J. Mezu-Ndubuisi, A. Maheshwari, The role of integrins in inflammation and angiogenesis, Pediatr. Res. 89 (2021) 1619–1626. 10.1038/s41390-020-01177-9.

[33] W.N. Addison, V. Nelea, F. Chicatun, Y.-C. Chien, N. Tran-Khanh, M.D. Buschmann, S.N. Nazhat, M.T. Kaartinen, H. Vali, M.M. Tecklenburg, R.T. Franceschi, M.D. McKee, Extracellular matrix mineralization in murine MC3T3-E1 osteoblast cultures: An ultrastructural, compositional and comparative analysis with mouse bone, Bone 71 (2015) 244–256. 10.1016/j.bone.2014.11.003.

[34] C. Pifferi, R. Fuentes, A. Fernández-Tejada, Natural and synthetic carbohydrate-based vaccine adjuvants and their mechanisms of action, Nat. Rev. Chem. 5 (2021) 197–216. 10.1038/s41570-020-00244-3.

[35] Z. Tu, Y. Zhong, H. Hu, D. Shao, R. Haag, M. Schirner, J. Lee, B. Sullenger, K.W. Leong, Design of therapeutic biomaterials to control inflammation, Nat. Rev. Mater. 7 (2022) 557–574. 10.1038/s41578-022-00426-z.

[36] Z. Li, K.L. Cheong, B. Song, H. Yin, Q. Li, J. Chen, Z. Wang, B. Xu, S. Zhong, Preparation of κ-carrageenan oligosaccharides by photocatalytic degradation: Structural characterization and antioxidant activity, Food Chem. X 22 (2024) 101294. 10.1016/j.fochx.2024.101294.

[37] S.D. Dutta, T. V. Patil, K. Ganguly, A. Randhawa, K.-T. Lim, Unraveling the potential of 3D bioprinted immunomodulatory materials for regulating macrophage polarization: State-of-the-art in bone and associated tissue regeneration, Bioact. Mater. 28 (2023) 284–310. 10.1016/j.bioactmat.2023.05.014.

[38] Y.H. Li, Y. Zhang, G. Pan, L.X. Xiang, D.C. Luo, J.Z. Shao, Occurrences and Functions of Ly6Chi and Ly6Clo Macrophages in Health and Disease, Front. Immunol. 13 (2022). 10.3389/fimmu.2022.901672.

[39] B. Cha, S.R. Shin, J. Leijten, Y. Li, S. Singh, J.C. Liu, N. Annabi, R. Abdi, M.R. Dokmeci, N.E. Vrana, A.M. Ghaemmaghami, A. Khademhosseini, Integrin-Mediated Interactions Control Macrophage Polarization in 3D Hydrogels, Adv. Healthc. Mater. 6 (2017). 10.1002/adhm.201700289.

[40] L.N. Raines, H. Zhao, Y. Wang, H.-Y. Chen, H. Gallart-Ayala, P.-C. Hsueh, W. Cao, Y. Koh, A. Alamonte-Loya, P.-S. Liu, J. Ivanisevic, C.-W.J. Lio, P.-C. Ho, S.C.-C. Huang, PERK is a critical metabolic hub for immunosuppressive function in macrophages, Nat. Immunol. 23 (2022) 431–445. 10.1038/s41590-022-01145-x.

[41] K. Tao, L. Xu, C. Cheng, F. Yuan, Y. Yu, L. Zhang, R. Li, R. Xia, H. Dong, X. Wang, ERK1/2 activation in anti-inflammatory effects and underlying signaling mechanisms, Inflamm. Res. 75 (2026) 148. 10.1007/s00011-026-02305-7.

[42] X. Pang, X. He, Z. Qiu, H. Zhang, R. Xie, Z. Liu, Y. Gu, N. Zhao, Q. Xiang, Y. Cui, Targeting integrin pathways: mechanisms and advances in therapy, Signal Transduct. Target. Ther. 8 (2023) 1. 10.1038/s41392-022-01259-6.

[43] M. Wan, W. Qin, C. Lei, Q. Li, M. Meng, M. Fang, W. Song, J. Chen, F. Tay, L. Niu, Biomaterials from the sea: Future building blocks for biomedical applications, Bioact. Mater. 6 (2021) 4255– 4285. 10.1016/j.bioactmat.2021.04.028.

[44] W. Cao, J. Jin, G. Wu, N. Bravenboer, M.N. Helder, J.L. Pathak, B. Zandieh-Doulabi, J.M.A. Hogervorst, S. Matsukawa, L.C. Geonzon, R.G. Bacabac, E.A.J.M. Schulten, J. Klein-Nulend, K-Carrageenan Stimulates Pre-Osteoblast Proliferation and Osteogenic Differentiation: A Potential Factor for the Promotion of Bone Regeneration?, Molecules 26 (2021) 6131. 10.3390/molecules26206131.

[45] J. Zhao, Q. Sun, J. Gu, X. Xu, M. Xia, H. Xia, Z. Zhao, From “immune silence” to “immune dialogue”: modification strategies for bone substitutes based on bone immunomodulatory characteristics, Front. Cell Dev. Biol. 13 (2025) 1–24. 10.3389/fcell.2025.1685907.

[46] B. Mi, L. Chen, Y. Xiong, Y. Yang, A.C. Panayi, H. Xue, Y. Hu, C. Yan, L. Hu, X. Xie, Z. Lin, W. Zhou, F. Cao, X. Xiao, Q. Feng, G. Liu, Osteoblast/Osteoclast and Immune Cocktail Therapy of an Exosome/Drug Delivery Multifunctional Hydrogel Accelerates Fracture Repair, ACS Nano 16 (2022) 771–782. 10.1021/acsnano.1c08284.

[47] S. Chen, H. Wang, D. Liu, J. Bai, H.J. Haugen, B. Li, H. Yan, Early osteoimmunomodulation by mucin hydrogels augments the healing and revascularization of rat critical-size calvarial bone defects, Bioact. Mater. 25 (2023) 176–188. 10.1016/j.bioactmat.2023.01.022.

[48] C. Du Cheyne, H. Tay, W. De Spiegelaere, The complex TIE between macrophages and angiogenesis, J. Vet. Med. Ser. C Anat. Histol. Embryol. 49 (2020) 585–596. 10.1111/ahe.12518.

[49] H. Newman, Y.V. Shih, S. Varghese, Resolution of inflammation in bone regeneration: From understandings to therapeutic applications, Biomaterials 277 (2021) 121114. 10.1016/j.biomaterials.2021.121114.

