## supplementary information for "Material-Intrinsic Osteo-Immunomodulation by Redirecting Innate Immune Recognition of a Sulfated Polysaccharide"

### 1. Materials and methods

Reagents

Gelatin from porcine skin (bloom 300) (CAS: 9000-70-8, Product Number: G1890), Kappa carrageenan (κC, CAS: 11114-20-8, Product Number : 22048) 250g, Alginic acid sodium salt from brown algae medium viscosity (referred to as alginate, CAS: 9005-38-3, Product Number: 71238; M/G ratio = 0.43). Collagenase from Clostridium histolyticum (CAS: C6885-25MG, product number: C0130), Chloroacetic acid (CA, CAS: 402923, product number: 402923), Methacrylic anhydride (MA, CAS: 276685, product number: 276685) were procured from Millipore Sigma Canada Ltd. Laponite XLG (referred to as nanoclay) was procured from BYK additives. Moo gloo TI was used as crosslinking enzyme microbial transglutaminase (mTG) (Enzyme Activity > 100 U/g). Simulated Body Fluid (SBF, CAS:BZ173) was procured from Biochemazone. All other general-purpose reagents were procured from local vendors and used as is.

Functionalization of κC

Carboxymethylation of κC (C-κC)

3 g κC were suspended in 60 mL of aqueous isopropanol 80% (v/v), 6 ml of 20% (w/v) aqueous NaOH was added dropwise over a period of 15 min and stirred at 55 °C for 1 h with vigorous stirring. Meanwhile, 2.4 g CA was dissolved for 30 min in 6 mL of 20% (w/v) aqueous NaOH solution at room temperature. The CA solution was added dropwise over a period of 20 min to the κC solution, and stirred for 4 hr at 55 °C. The reaction products were recovered through vacuum filtration and washed thrice with 80% isopropanol and once with pure isopropanol, followed by oven drying at 50 °C overnight. The dried polymer was dissolved in de-ionized water (DIW) at 0.5% (w/v) and dialyzed against DIW using 7,000 D maximum molecular weight cut off (MWCO) membrane. Followed by lyophilization for subsequent analysis or usage.

Methacrylation of κC (M-κC)

100 ml of 1% (w/v) aqueous solution of κC maintained at 50 °C and pH to 8.0 was prepared. MA was added dropwise to the solution to a final concentration of 10% (v/v) and allowed to react for 6 hours at 50 °C in dark. The pH (8.0) of the reaction was periodically adjusted with 5.0 M NaOH. The M-κC solutions were dialyzed against DIW using 12-14 kDa MWCO membranes in dark at 4 °C for 5 days, followed by lyophilization and protected from light during subsequent analysis or usage.

Bioink synthesis and printability studies

All bioinks were prepared through an optimised two step regime as previously reported. First, dilute 0.5% (w/v) solution of individual components (i.e. gelatin, alginate, nanoclay, and carrageenans) in DIW were sterile filtered and mixed to achieve relative weight fractions similar to those reported in our previous study [1]. Next, the sterile solutions were lyophilised and reconstituted at appropriate concentration in DIW. These were supplemented immediately before printing with appropriate amount of mTG stock solution (sterile filtered) to achieve a final enzyme concentration of 20 U/g of gelatin. Appropriate cell lines (MC3T3-E1 subclone 4) were further incorporated at concentrations of 5x10^6^/ml to prepare cell-laden bioinks immediately prior to bioprinting for in-vitro experiments.

Gels of 5% (w/v) of κC, C-κC or M-κC were referred to as κC gel, C-κC gel or M-κC gel, respectively. Similarly, bioinks (comprising polymer blends) were referred to as κC bioink, C-κC bioink or M-κC bioink.

All printing experiments were performed using acellular inks on Axo A3 bioprinting platform procured form Axolotl Biosystems Ltd. using G22 conical nozzle unless specified otherwise. Extrudability and filament formation capability was examined by manually increasing extrsuion pressure range till continuous flow was achieved. Pressure of 8-20 psi at room temperature was sufficient to extrude all inks. Shape fidelity was evaluated by printing a lattice of 15 x 15 x 5 mm at 10 mm/s print speed with print bed maintained at 10 ⁰C.

Post-printing the bioinks were crosslinked using a combination of enzymatic (mTG present in bioink) and ionic methods, by immersion in a crosslinking bath having 0.1 M each of aqueous CaCl_2_ and KCl at 37 ⁰C for 15 min, followed by rinsing with PBS twice and immersion in appropriate culture medium in CO_2_ incubator maintained at 37 ⁰C.

Polymer and bioink characterization

The chemical structures of freeze-dried samples were characterized by Fourier transform infrared spectroscopy (FTIR, PerkinElmer, US) in ATR mode and scanning range of 4000–500 cm−1, with 32 scan repetitions. All zeta potential measurements for 5 mg/ml aqueous solution (κC, C-κC and M-κC) using a zeta potential analyzer (Brookhaven instruments ZetaPlus) at room temperature and neutral pH.

The static water contact angle was measured using dried polymer films (κC, C-κC and M-κC) on contact angle instrument (DataPhysics Instrument, US).

Weight average molecular weight (Mw) was characterized by gel permeation chromatography (GPC) on a Tosoh EcoSEC instrument (model HLC-8320 version 2.01) equipped with three TSKgel PWLXL columns in series, with double flow refractive index detector. 0.2 M NaNo3 was used as the eluent at 40 °C with a flow rate of 0.6 mL/min. The system was calibrated against monodisperse polystyrene standards and data processing was performed using the EcoSEC Data Analysis software (version 1.14).

The ^1^H NMR spectra of κC, C-κC and M-κC (1% w/v solution in deuterated water, D_2_O) at 500 MHz, 25 °C, 6.000 s acquisition times, pulse angle 45° and 5.0 s relaxation delay. The solid state ^13^C NMR spectrum was measured at 125 MHz accumulated over 10,000 scans with pulse delay of 0.2 s and an acquisition time of 2.0 s. Both observations were performed on Agilent DD2 NMR Spectrometer and were analyzed using 1D NMR Processor software (MestReNova-15.1.0-38027). Phase correction was applied to obtain accurate absorptive peaks, followed by a baseline correction to obtain the integrals of the peaks of interest.

For M-κC, chemical shifts were normalized against the protons of the methylene group of the D-galactose units (G) as an internal standard, which is present at δ = 3.89 ppm. The degree of substitution (DS) was calculated referring to the peaks at δ = 1.9–2 ppm (methyl) and δ = 5.5–6 ppm (double bond region) as percentage (%) of the free hydroxyl groups (-OH) substituted with methacrylate groups [2].

For C-κC, DS was calculated from as described by Madruga et al. [3], using the integral of the methylene proton peaks (of the ^1^H NMR spectrum) in the range of chemical shift from 3.4 ppm to 5.2 ppm, according to Eq. 1. This is the region where 2-O- and 6-O-substitutions of the β-D-galactopyranose-4-sulfate unit (G) and 2-O-substitution of the 3,6-anhydro-D-galactopyranose moiety (DA) induce their respective low-field shifts.

$$DS= \sum x_{i}$$

$x_{i}= \frac{A [proton(s) of C-\kappa C at O_{i}]}{A \left[ proton\left( s \right)of \kappa C at O_{i} \right] + A [proton(s) of C-\kappa C at O_{i}]}$	Eq 1

A represents the peak area; O is the oxygen atom at position *i* (positions 2 and 6 of the β-D-galactopyranose-4-sulfate unit (G) and 2-O-substitution of the 3,6-anhydro-D-galactopyranose moiety (DA)); *x_i_* is the partial DS.

Degradation behaviour was evaluated using cylindrical samples (ɸ8 x 5 mm) of 5% w/v κC gels and bioinks were prepared in 3D printed molds and crosslinked as usual. The samples were incubated at 37 ⁰C in 10 ml SBF without collagenase for κC gels and with 5 U/ml collagenase for bioink samples, medium change every 48-72 hours.

All rheological investigations were done on crosslinked gels or bioinks using TA Instruments DHR3 Hybrid Rheometer. Amplitude sweeps were done at 22 °C, 10 rad/s frequency and strain range of 0.01 – 100%. Frequency sweeps were done at same temperature values, 0.5% strain amplitude and frequency range of 0.05 – 100 rad/s. The shear-recovery of the bioinks was also assessed using 15-second-long steps of 0.1% and 100% strain amplitudes, similar temperatures as above and 10 rad/s frequency.

In-vitro studies

Immune response of κC, C-κC and M-κC was assayed using murine macrophages RAW 264.7 (cat. TIB-71, American Type Culture Collection or ATCC). For experiments, cells of passage 4-8 were used. Cells were grown and maintained in 75 cm^2^ culture flasks (cat. 83.3911.002, Sarstedt AG & co.) in complete medium containing DMEM (cat. 30-2002, ATCC) supplemented with 10% fetal bovine serum (FBS, cat. 12483020, Invitrogen) and 1x antibiotics (cat. P4333-100ML Penicillin-Streptomycin, Sigma-aldrich) in a humidified atmosphere with 5% CO_2_ in air at 37 °C. The medium was changed every 2 days. Cells were harvested using cell scraper before examination.

RAW 264.7 cells were treated with κC, C-κC and M-κC containing medium at optimised concentration (200 μg/ml), untreated specimen (NT, comprising medium alone) was used as negative control. 100 ng/ml of Lipopolysaccharide (L2630, Sigma-aldrich) for M1 polarization and 10 ng/ml IL-4 mouse (I1020, Sigma-aldrich) for M2 polarization were used as positive controls. TAK-242 (CAS: 243984-11-4, MedChemExpress) at a final concentration of 5 µM was used for TLR4 inhibition.

MC3T3-E1 pre-osteoblasts were obtained from the American Type Culture Collection (cat. CRL-2593 ATCC). For experiments, cells of passage 10-15 were used. Cells were grown and maintained in 75 cm^2^ culture flasks (cat. 83.3911.002, Sarstedt AG & co.) in complete medium containing α-MEM (cat. 12571063, Gibco) supplemented with 10% fetal bovine serum (FBS, cat. 12483020, Invitrogen) and 1x antibiotics (cat. P4333-100ML Penicillin-Streptomycin, Sigma-aldrich) in a humidified atmosphere with 5% CO_2_ in air at 37 °C. The medium was changed every 2-3 days. Immediately prior to bioprinting, cells were harvested using 0.25% trypsin (with EDTA, cat. 25200056, Gibco) at 37 °C, resuspended in complete medium and carefully mixed with sterile bioink using syringe mixing.

Conditioned medium comprising of 1:1 mixture of supernatant from RAW 264.7 cell culture after 24 hrs from repective groups (as described in Table S4) and osteogenic induction medium (OIM) comprising of 0.1 mg/mL ascorbic acid (Sigma-Aldrich) and 10 mM β-glycerophosphate (cat. G9422, Sigma-Aldrich) in complete medium was used. Alginate gels (2% w/v) were used as negative controls (NT).

Determination of cell proliferation was done using Resazurin sodium salt (cat. R7017-1G, Sigma-Aldrich) at predetermined time points, as per manufacturer’s recommendation and quantified in flourescence mode using Tecan Infinite 200 Pro microplate reader. Reactive Oxygen Species (ROS) was determined using 2′,7′-Dichlorofluorescein diacetate staining (cas. 35845-5G, MilliporeSigma Canada Ltd) as recommended by Kim et al. [4]. Nitric oxide (NO) and alkaline phosphatase (ALP) expression were determined using the Griess assay (Cell Signaling Technology, cat. 13547S) and p-Nitrophenyl Phosphate (PNPP) substrate (New England Biolabs, cat. P0757S) respectively, as per manufacturer's recommendations. Mineralization was quantified by Alizarin-Red S (ARS) staining (MilliporeSigma Canada Ltd, cat. TMS-008-C), followed by acetic acid extraction, neutralization with ammonium hydroxide, and colorimetric detection at 405 nm as recommended by Gregory et al. [5]. Total protein concentration was determined using Bradford reagent (BioShop Canada, cat. BRA222.250). For quantification, all assays (NO, ALP, ARS, and protein) were referenced against a standard curve, with NO, ALP, and ARS results normalized to total protein using a BSA standard.

For immunostaining cells partial degradation of the gel matrix was done by incubating scaffolds at 4 °C for 30-60 min in 50 mM EDTA in PBS (pH 7.4-8.0). Harvested cells were rinsed and then fixed with 4% paraformaldehyde solution (cat: 28908, Thermo Scientific) at room temperature for 10 min. Followed by incubation for 60 min in blocking buffer comprising of 5% normal goat serum (cat. 16210064, Gibco), 1% Bovine Serum Albumin (cat. ALB003.25, BioShop Canada) and 0.1% Tween20 (cat. TWN510.500, BioShop) in PBS. Subsequently incubated in primary or conjugated primary antibodies overnight at 4 °C and then in Alexa Fluor 568 goat anti-rabbit IgG (cat. A11011, Invitrogen, 1:500) or Alexa Fluor 647 goat anti-rabbit IgG (cat. 21235, Invitrogen, 1:500) at room temperature for 60 min. Counter-staining was done using Phalloidin FITC (ab235137, Abcam) and Hoechst 33342 (cat. ab228551, Abcam).

Primary antibodies used were, Osteopontin/SPP1 (E4O2F) Rabbit mAb (cat. 27927, Cell signalling technology), CD206/MRC1 (E6T5J) XP® Rabbit mAb (cat. 24595, Cell signalling technology), iNOS (D6B6S) Rabbit mAb (cat. 13120, Cell signalling technology), p44/42 MAPK (Erk1/2) (137F5) Rabbit Monoclonal Antibody (cat. 4695S, Cell signalling technology), and Phospho-Paxillin (Tyr118) (E9U9F) Rabbit Monoclonal Antibody (cat. 69363S, Cell signalling technology) at dilution 1:500. The conjugated antibodies were BD Horizon RealRed™ 688 (RR688) mLy-6C (AL-21) (cat. 572403, BD Biosciences) and F4/80 (cat. 572426) used as is at dilution 1:200.

Leica Stellaris 5 LightSheet/Confocal Microscope was used for all imaging. Image analysis and quantification was done using Fiji software [6].

Two step RT-qPCR was used for gene expression analysis such that RNA extraction (cat. NK051-50, PuroSPIN™ Total RNA Purification Kit, Luna Nanotech), followed by cDNA synthesis (cat. BIO-65053, SensiFAST cDNA synthesis kit, Bioline) and then by qPCR (1725270, SsoAdvanced Universal SYBR Green Supermix, Bio-Rad) on roche lightcycler 96 for 40 cycles. Relative expression of target genes was calculated by the 2^−ΔΔCt^ method. The primer sequences were beta-actin-F (house keeping gene) CATTGCTGACAGGATGCAGAAGG, Col1a1-F CCTCAGGGTATTGCTGGACAAC, VEFGa-F CTGCTGTAACGATGAAGCCCTG, Runx2-F CCTGAACTCTGCACCAAGTCCT, BMP2-F AACACCGTGCGCAGCTTCCATC, OCN-F GCAATAAGGTAGTGAACAGACTCC, Il-10-F CGGGAAGACAATAACTGCACCC, TLR4-F AGCTTCTCCAATTTTTCAGAACTTC, TNF-a-F GGTGCCTATGTCTCAGCCTCTT, IL-1beta-F TGGACCTTCCAGGATGAGGACA, IL-1RA-F TGTGCCTGTCTTGTGCCAAGTC, and Arg1-F CATTGGCTTGCGAGACGTAGAC.

For parafin embedded in-vivo samples miRNeasy FFPE Kit (cat. 217504, Qiagen) was used for RNA extraction. Additionally, primers for interleukin 4 (IL4, Ensembl: ENSOCUG00000011943), Tumor necrosis factor (TNF, Ensembl: ENSOCUG00000006698 ), and the house keeping gene GAPDH (Ensembl: ENSOCUG00000025023) were used.

Animal studies

The present study was carried out with the prior approval of the ethical committee from the Institutional Animal Ethics Committee (IAEC), Faculty of Veterinary Science, West Bengal University of Animal and Fishery Sciences (WBUAFS), Kolkata, India (Permission number 763/Go/Re-S/ReRc-L/03/CCSEA/54/2023-24, dated February 02, 2024).

In vivo osteogenic study

In vivo bone regeneration efficacy of test groups κC, C-κC and M-κC bioinks was assessed using a femur distal lateral condylar defect in adult white (albino) New Zealand rabbits of both sexes weighing 1.7 to 2.2 kg. The distal femoral condyle was prepared and sterilized by cleaning off the fur and scrubbing it with antiseptic lotion on the bilateral aspect. Preoperatively, the animals did not require fasting to prevent hypoglycemia. Combined intramuscular injections of xylazine hydrochloride (Xylaxin®, Indian Immunologicals, India), 4 mg per kg body weight, and ketamine hydrochloride (Aneket®, Neon Laboratories Limited, India), 33 mg per kg body weight, were used to anesthetize the rabbits before surgery. Subsequently, a gauze bandage was used to roll the lower portion of the hind limb, and a sterile drape was used to cover it. Followed by a bilateral, 4 cm-long skin incision created in the lateral condylar part of the femur in each animal. The periosteal portion of the femoral condyle was then exposed by incising the muscles. Using a dental micromotor drill, a bilateral cylindrical defect of φ4.8 mm was made on the lateral side of the femur's distal epiphysis, which was plugged with TRICE ink-based scaffolds as test groups and empty defects as the negative control. In each set of experiments, twelve rabbits each, totaling twenty-four animals, for two-time points (three animals at each time point and bilateral implantation). The continuous irrigation of normal cold saline was performed to avoid heat-induced necrosis of the bone during drilling. The bleeding from the marrow cavity during drilling was controlled by exerting thumb pressure using an aseptic gauze. Before the implantation of the scaffolds, a few drops of gentamycin solution were flushed on the implanted area. Post implantation, the muscles were apposed using chromic catgut no. 2-0 in a continuous suture pattern. Finally, the outer skin was closed with polyamide no. 2-0 in an interrupted pattern. Post-surgery, all the animals were administered the antibiotics cefotaxime sodium at a dose rate of 10 mg per kg body weight (in. Taxim® 100 mg, Alkem Health Sciences, India) at every 12 h interval, and to reduce inflammation, the anti-inflammatory drug Meloxicam, at a dose rate of 0.2 mg per kg body weight (in. Melonex® 2.5 mg mL^−1^, Intas Pharma, India), was given intramuscularly every 24 h for five days. The wounds were redressed using 5% w/v povidone-iodine (Nicodine®, Abbott, India) and antibiotic mupirocin ointment (T-bact®, Glaxo Smith Kline, India) for ten consecutive days.

Chronological radiographs taken at 0, 30, and 60 days were used to analyze the implant's position and the growth of newly formed osseous tissue surrounding the implanted area. Bone samples were harvested at two-time points: 30 and 60 days. Gross images of the retrieved bone samples with the implants were also recorded at these time points.

To evaluate new bone formation, oxytetracycline hydrochloride (Zydus AH, India) was injected intramuscularly at 25 mg per kg body weight for 25 days before sacrificing the animals at 30- and 60-days time points. Injections were given on days 5, 6, 13, and 14 postoperatively in a 2-6-2 manner for 30-day group. Similarly, injections were given on days 35, 36, 43, and 44 for 60-day group. Following ethical protocols for animal experimentation, the implanted bone samples were retrieved, and then a diamond saw cutter (low-speed) was used to create transverse sections of the bone, approximately 1–2 mm thick, from the area where the implant had been placed. To prepare the ground sections for analysis, the undecalcified samples were ground to a thickness of 15–20 μm using sandpaper of varying grades. The samples were kept wet during grinding by intermittently immersing them in water. Throughout the grinding process, a microscope with 10× magnification was employed to ensure the preservation of the bone's structural features and transparency. The prepared samples were examined under UV light using a Leica DM 2000 Bright Light (Leica Microsystem, Germany) fluorescence microscope with the Leica QWin software to find newly formed osseous tissue. Using this UV light, regenerated new bone fluoresced with a golden yellow colour due to OTC labelling, and the old bone appeared with a dark sea green colour. To measure the production of new bone, the area of the pixels with the golden yellow colour was measured in μm^2^ and then converted into a percentage.

Following the sacrifice of rabbits, the implanted bone samples were thoroughly cleaned with normal saline after 30 and 60 days and then preserved in a 10% formaldehyde solution. Goodling and Stewart's solution, which contains 5 mL of formalin, 15 mL of formic acid, and 80 mL of distilled water, was used to decalcify the bone tissues. The samples of decalcified bone were fixed with 4% paraformaldehyde before being embedded in paraffin. The materials were cut into 4 μm sections and stained with hematoxylin and eosin (H&E). Furthermore, to study the collagen component of the extracellular matrix (ECM), Masson's trichrome stain was used. Images in both cases were photographed using a bright-field microscope (Leica DM 2000, Germany).

To examine bone–implant interactions at the interface, cross-sections of the samples were imaged using a JEOL FE-SEM (JSM-7610FPlus). Bone tissue was embedded in Osteo-Bed Bone Embedding Kit (cat. 17734, Polysciences) by mixing 3.5 g of catalyst with 100 mL of resin via magnetic stirring for 5 hours. The resin was stored at 8°C and used within its 4-week shelf life. Embedded samples were hardened in sealed vials in a 45°C water bath for 48 hours. Once hardened, the resin blocks were sectioned to expose the bone–implant interface for FE-SEM imaging.

In vivo biocompatibility study

For a biocompatibility study, eight white (albino) New Zealand rabbits of both sexes, weighing between 1.7 and 2.2 kg, were selected. The animals were randomly divided into four groups, with two rabbits in each group, for two-time intervals (7 and 21 days), with two implants per animal. The tested materials included κC gel, C-κC gel, M-κC gel, and PLGA (Resomer® RG 503, cat. 739952, MilliporeSigma Canada Ltd) as immunogenic control. The rabbits were anaesthetised with combined intramuscular injections of xylazine hydrochloride (Xylaxin®, Indian Immunologicals, India) at 4 mg per kg body weight, and ketamine hydrochloride (Aneket®, Neon Laboratories Limited, India) at 33 mg per kg body weight, administered into the thigh muscle. After 10 minutes, the depth of anaesthesia was checked by the loss of the ear pinch reflex. The animal was positioned on its ventral side on the surgical table, and the fur was shaved using chlorhexidine lotion and the area was then washed with tap water. The surgical area after shaving was disinfected with 5% povidone-iodine solution (Betadine, Win-Medicare Pvt. Ltd, India) before performing the incision. A small incision was made in the dorsal scapular region on both the left and right sides, and subcutaneous pockets were created by blunt dissection. The implants were carefully placed into the pockets, and the incision was closed with a polyamide no. 2-0 in a simple interrupted manner. Animals were monitored until they recovered. The tissue samples from the implantation site were collected at 7 and 21 days, preserved in 10% formaldehyde solution, and fixed for 24 hours. The tissue samples were processed for paraffin embedding and 4 μm longitudinal serial sections using a soft tissue microtome, then stained with hematoxylin and eosin.

Statistical analysis

All experiments were performed in triplicate, unless specified otherwise. Experimental data are presented as mean ± standard deviation (SD). Statistical analysis was performed using a one-way analysis of variance (ANOVA) with Tukey’s multiple comparison test (OriginPro 2025). All p-values less than 0.05 were considered to be significant.

### 2. Supplementary Tables

Table S1: FT-IR peak assignment.

| **Ingredient** | **Wavenumber (cm^-1^)** | **Peak type** | **Peak assignment** | **Reference** |
| --- | --- | --- | --- | --- |
| **Kappa Carrageenan (κC)** | 3401 | broad | -OH stretch | [7,8] |
|  | 1641 | medium | H_2_O |  |
|  | 1241 | broad | O=S=O |  |
|  | 1037 | split | Glycoside link |  |
|  | 925 | sharp | Ether 3,6 galactose |  |
|  | 844 | sharp | –O-SO_3_ |  |

Table S2: NMR peak integration

| **Sample** | **Ring Protons (3.4–4.2 ppm)** | **DA1 Area** | **G1 Area** | **DA1/Ring** | **G1/Ring** |
| --- | --- | --- | --- | --- | --- |
| **κC** | 7717 | 1782 | 753 | 0.231 | 0.098 |
| **C-κC** | 10304 | 2641 | 809 | 0.256 | 0.079 |
| **M-κC** | 10303 | 3243 | 700 | 0.315 | 0.068 |

Table S3: Shear-recovery of κC-based bioinks.

| **Bioink** | **Shear recovery (%)** |
| --- | --- |
| **κC bioink** | 75.1 ± 3.4 |
| **M-κC bioink** | 71.6 ± 4.6 |
| **C-κC bioink** | 68.4 ± 3.9 |

Table S4: Conditioned medium used for osteogenic studies.

| **Group** | **3D culture in** | **Supernatant from RAW264.7 in*** | **Mixing ratio with  OIM^◊^** |
| --- | --- | --- | --- |
| **NT** | 2% alginate | Untreated (NT) | 1:1 |
| **κC** | κC bioink | κC (200 µg/ml) | 1:1 |
| **M-κC** | M-κC bioink | M-κC (200 µg/ml) | 1:1 |
| **C-κC** | C-κC bioink | C-κC (200 µg/ml) | 1:1 |

* after 24 hrs
^◊^ Osteogenic induction medium

### 3. Supplementary Figures

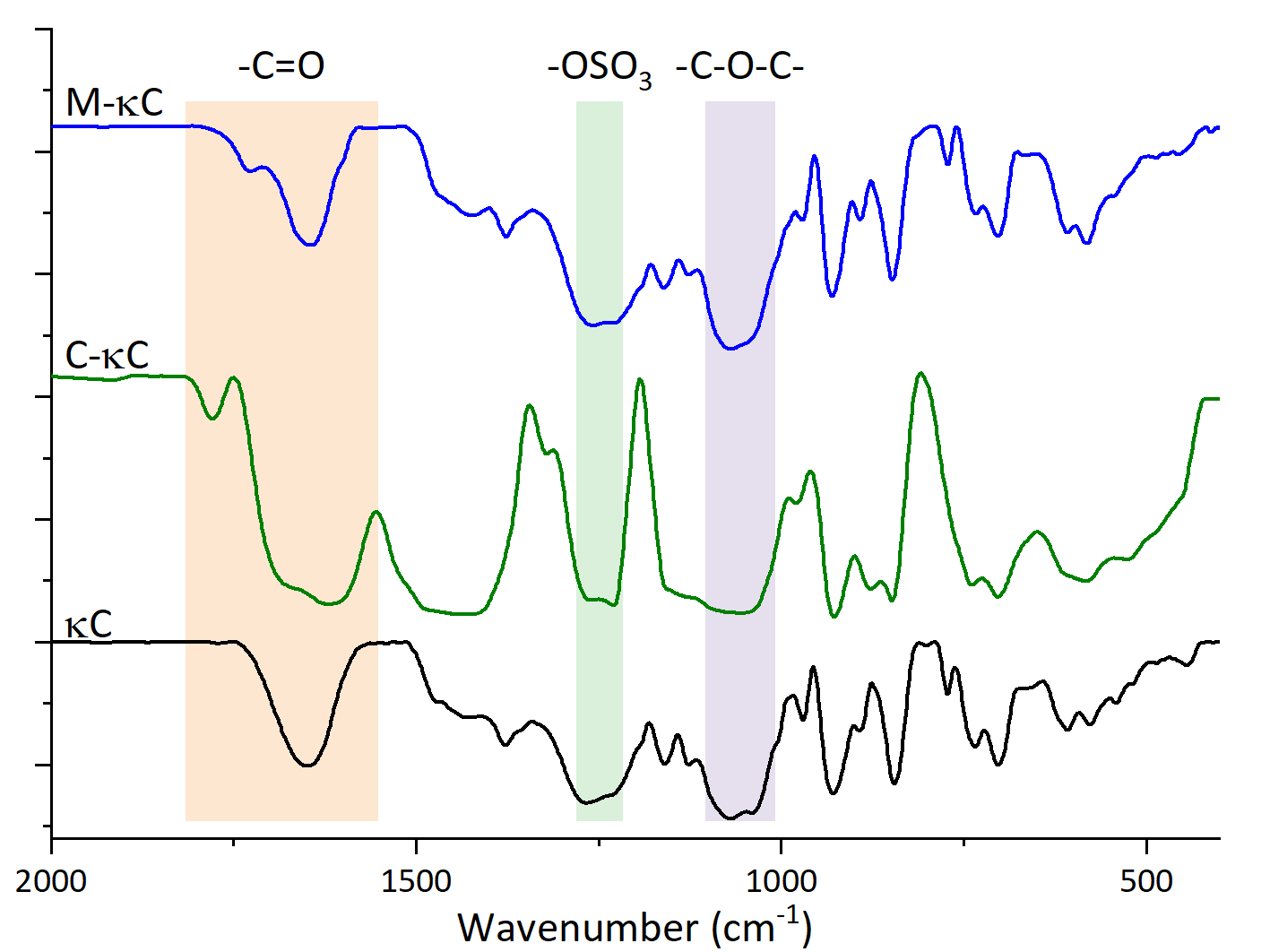

Figure S1: Fourier transform infrared (FT-IR) spectra of κ carrageenan (κC), carboxymethyl κC (C-κC), and methacryloyl κC (M-κC), indicating preservation of the core κC structure along with functional modification of κC backbone.

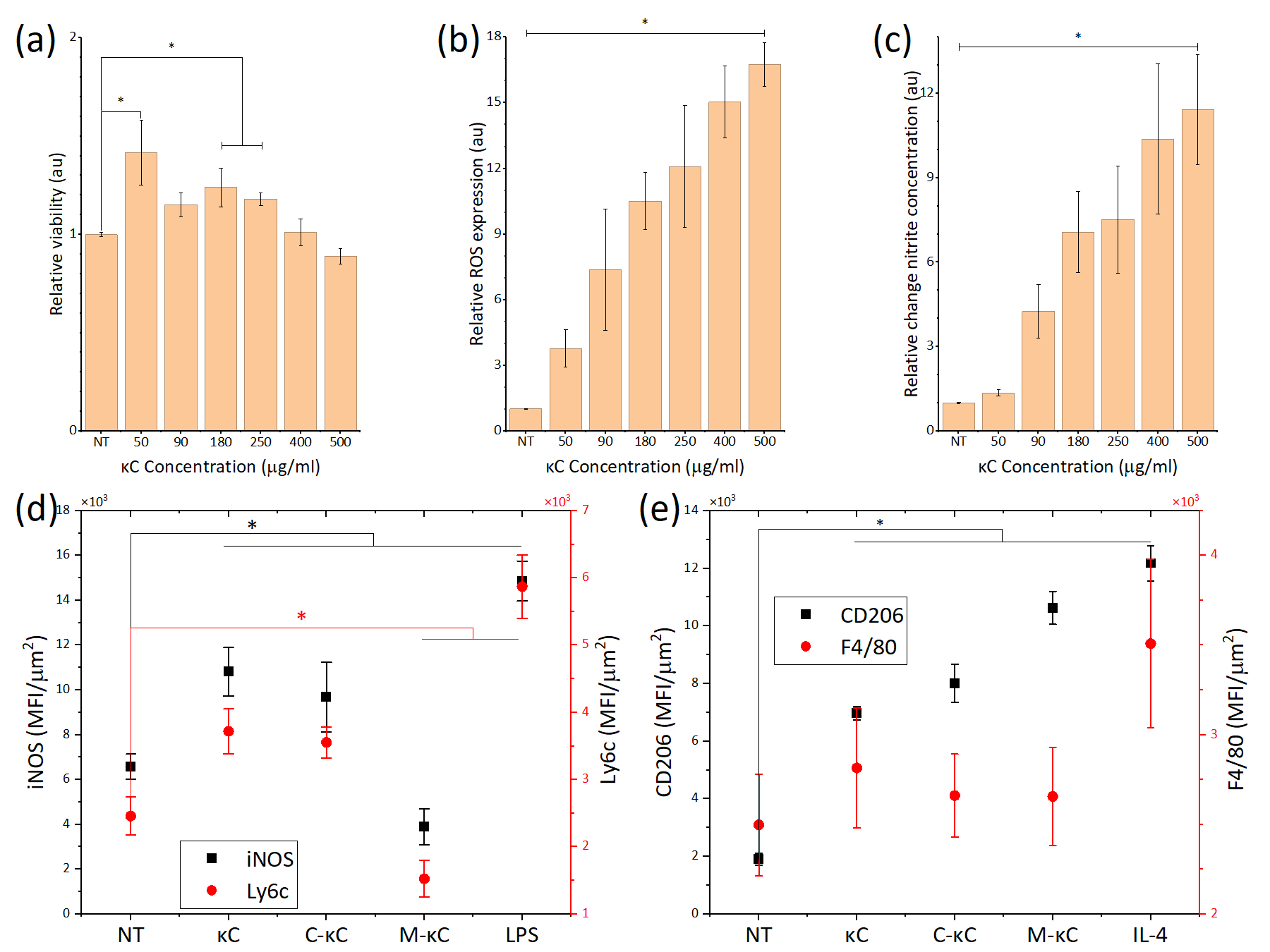

Figure S2: Initial screening of the feasible κC concentration determined by examining the dose dependent response of RAW264.7 cells to κC (0-500 μg/ml) after 24 hrs (a) relative metabolic viability (b) relative expression of intracellular reactive oxygen species, and (c) nitrite production. Quantitative mean fluorescence intensity (MFI) per unit cell area for (b) iNOS and Ly6c expression and (c) CD206 and F4/80 expression.

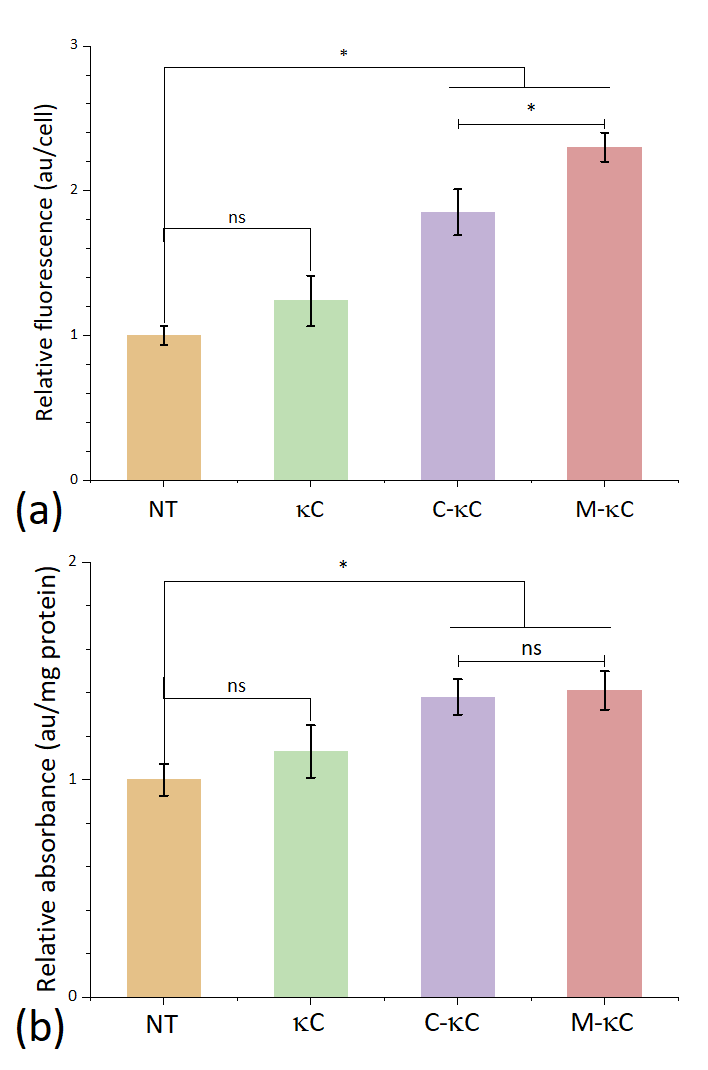

Figure S3: (a) Quantitative mean fluorescence intensity (MFI) per cell for OPN expression. (b) Relative absorbance observed from quantitative assessment of mineralization (normalised with protein expression).

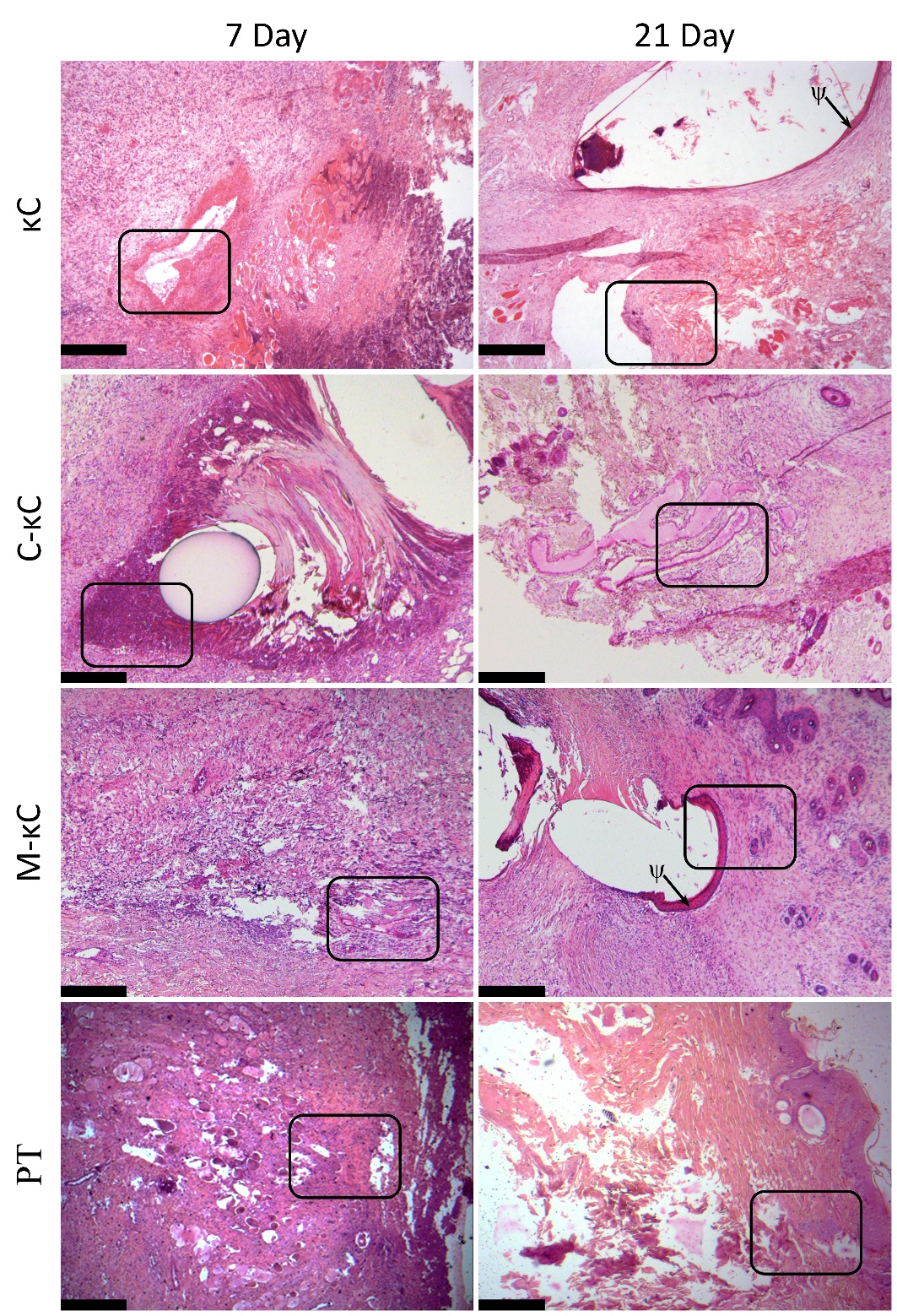

Figure S4: Low-magnification composite micrographs showing the H and E-stained histological section from rabbit dorsal subcutaneous implantation, encircled areas show region of interest for higher magnification images shown in figure 6. κC gel, C-κC gel, M-κC gel, and positive control (PT) after 7-days and 21-days (scale bar = 200 µm). ψ represents fibrous capsule.

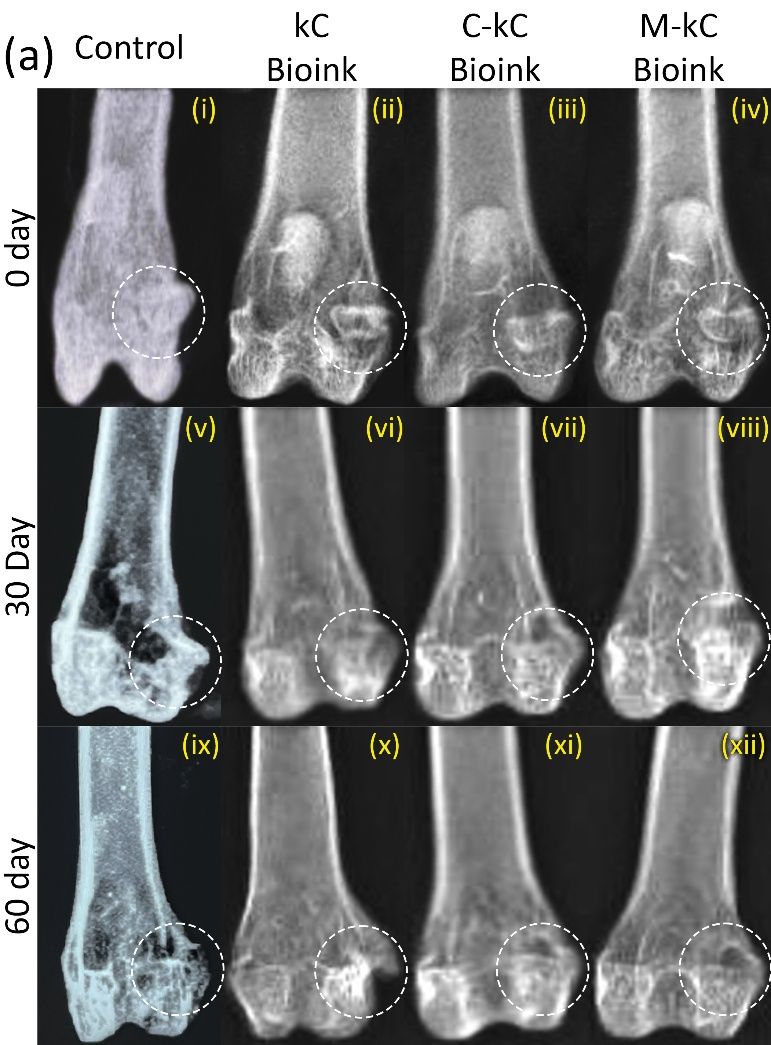

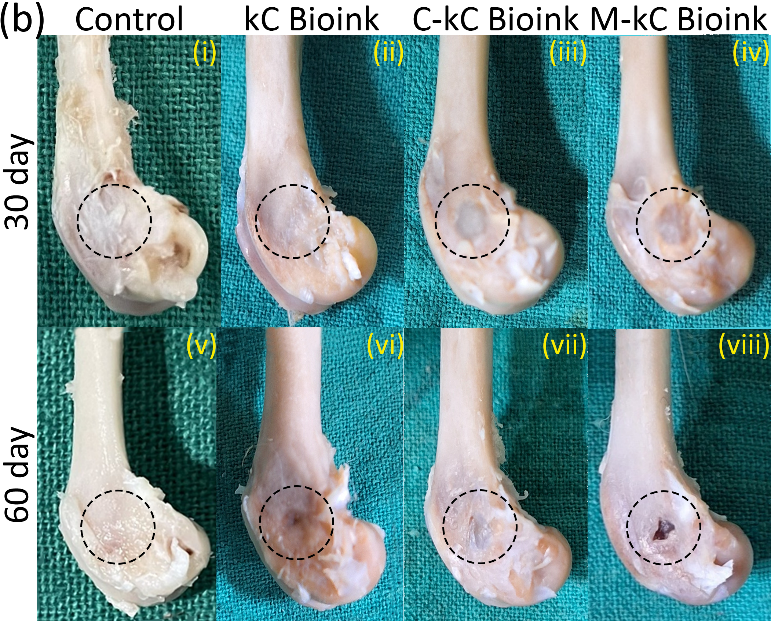
Figure S5: (a) i-xii Radiographic pictographs at 0-day, 30-days, and 60-days post implantation with negative control (left), κC bioink, C-κC bioink, and M-κC bioink (right) specimen in rabbit femur model (white dotted circle: implanted area).

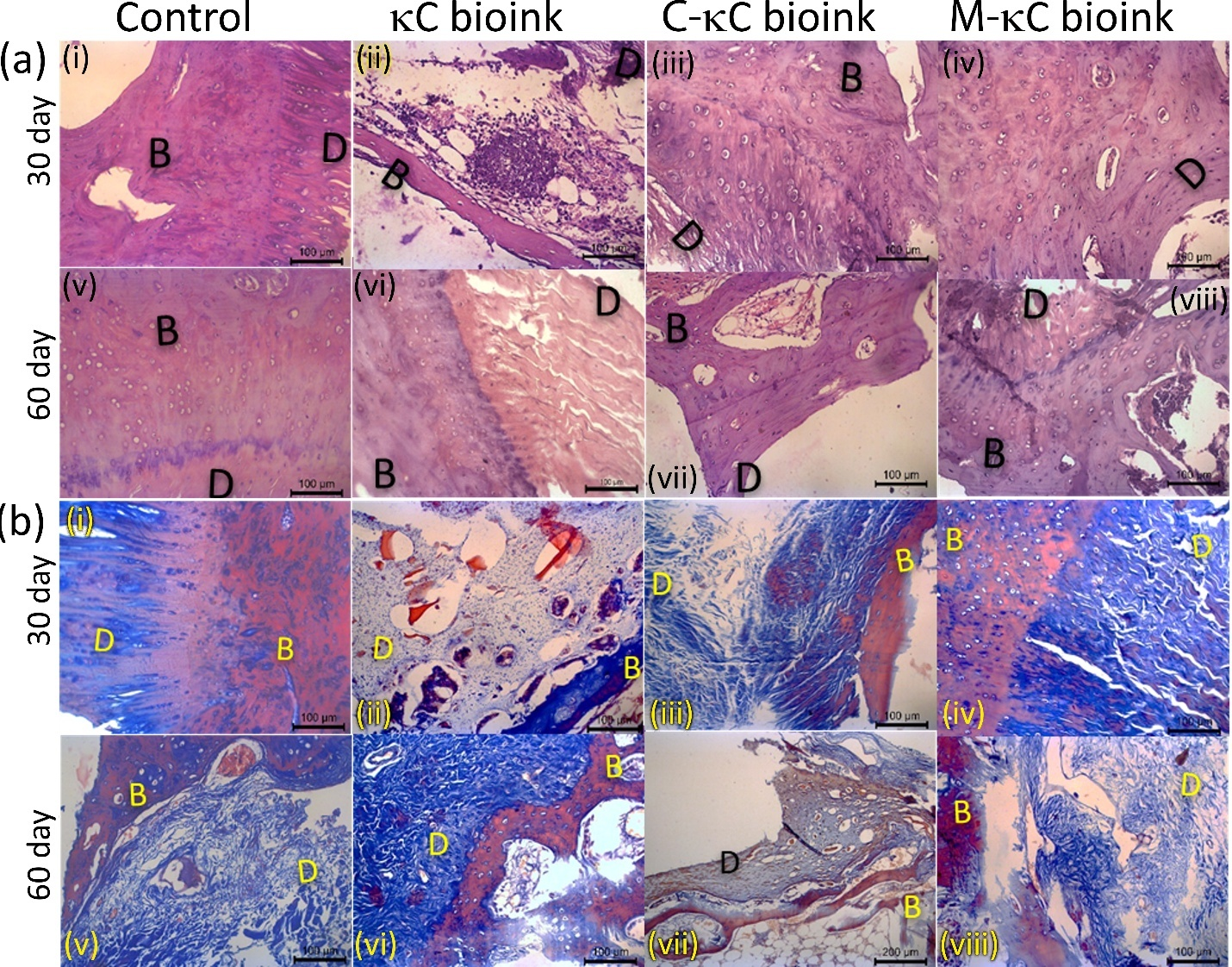

Figure S6: (a) i-vii Representative micrographs of H&E-stained histological sections (scale bar 100 µm) (B: host bone, D: defect site, and P: polymorphonuclear cell), showing significant amount of mature bone formation with C-κC bioink and M-κC bioink at 60-days, but inflammatory infiltration (30 day) and cartilaginous appearance (60 day) with κC bioink. (b) i-vii Masson’s trichome stained histological sections mirroring trends from H&E stain, with highest amount of mature collagen seen with C-κC bioink (scale bar= 100 µm) (B: host bone and D: defect site).

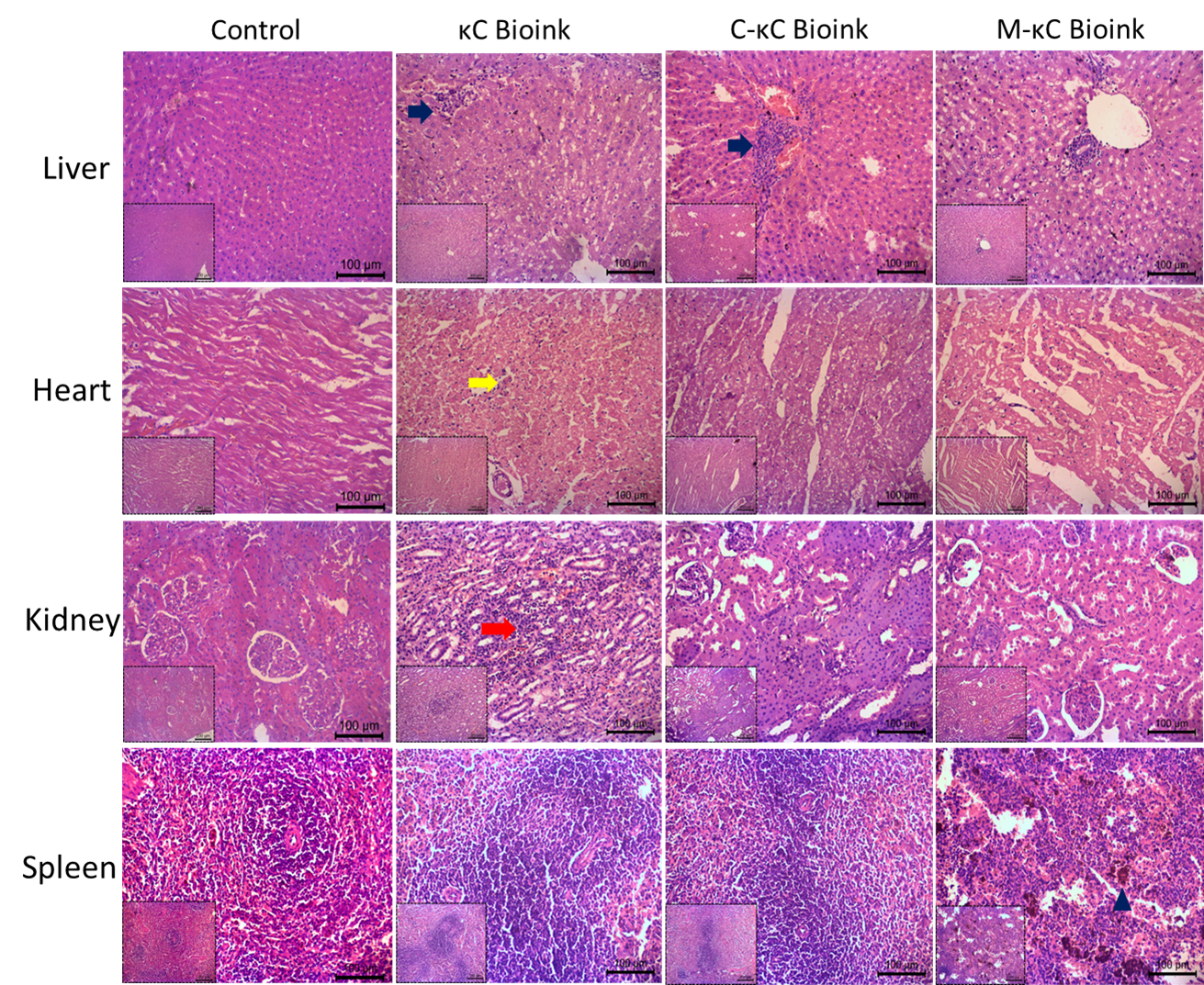

Figure S7: Representative micrographs of H&E-stained histological sections of different organs
(a) Liver, (b) Heart, (c) Kidney, and (d) Spleen of test subjects treated with different bioinks (scale bar: 100 µm and 200µm for inset)

### 4. References

[1]	T. Gupta, P. Rath, V. Pakharenko, A. Vyas, L. Hofsass, A. Jalali, S.K. Nandi, E.D. Sone, S.B. Ghosh, S. Bandhyopadhyay-Ghosh, M. Sain, Bioinspired thermoreversible bioink orchestrates focal adhesion-dependent osteogenesis, Trends Biotechnol. (2025). https://doi.org/10.1016/j.tibtech.2025.09.007.

[2]	S.M. Mihaila, A.K. Gaharwar, R.L. Reis, A.P. Marques, M.E. Gomes, A. Khademhosseini, Photocrosslinkable kappa-carrageenan hydrogels for tissue engineering applications, Adv. Healthc. Mater. 2 (2013) 895–907. https://doi.org/10.1002/adhm.201200317.

[3]	L.Y.C. Madruga, R.M. Sabino, E.C.G. Santos, K.C. Popat, R. de C. Balaban, M.J. Kipper, Carboxymethyl-kappa-carrageenan: A study of biocompatibility, antioxidant and antibacterial activities, Int. J. Biol. Macromol. 152 (2020) 483–491. https://doi.org/10.1016/j.ijbiomac.2020.02.274.

[4]	H. Kim, X. Xue, Detection of total reactive oxygen species in adherent cells by 2’,7’-dichlorodihydrofluorescein diacetate staining, J. Vis. Exp. 2020 (2020) 1–5. https://doi.org/10.3791/60682.

[5]	C.A. Gregory, W.G. Gunn, A. Peister, D.J. Prockop, An Alizarin red-based assay of mineralization by adherent cells in culture: Comparison with cetylpyridinium chloride extraction, Anal. Biochem. 329 (2004) 77–84. https://doi.org/10.1016/j.ab.2004.02.002.

[6]	J. Schindelin, I. Arganda-Carreras, E. Frise, V. Kaynig, M. Longair, T. Pietzsch, S. Preibisch, C. Rueden, S. Saalfeld, B. Schmid, J.Y. Tinevez, D.J. White, V. Hartenstein, K. Eliceiri, P. Tomancak, A. Cardona, Fiji: An open-source platform for biological-image analysis, Nat. Methods 9 (2012) 676–682. https://doi.org/10.1038/nmeth.2019.

[7]	J.W.Y. Liew, K.S. Loh, A. Ahmad, K.L. Lim, W.R. Wan Daud, Synthesis and characterization of modified κ-carrageenan for enhanced proton conductivity as polymer electrolyte membrane, PLoS One 12 (2017) e0185313. https://doi.org/10.1371/journal.pone.0185313.

[8]	C. Tranquilan-Aranilla, N. Nagasawa, A. Bayquen, A. Dela Rosa, Synthesis and characterization of carboxymethyl derivatives of kappa-carrageenan, Carbohydr. Polym. 87 (2012) 1810–1816. https://doi.org/10.1016/j.carbpol.2011.10.009.
